# Iron speciation and bioaccessibility of soy flour enriched white bread: insights from synchrotron XAS, INFOGEST 2.0 digestion and the *Gallus gallus* intra-amniotic model

**DOI:** 10.64898/2026.12.10.772763

**Authors:** Rucha Patil, Cydney Jackson, Oscar Carey-Fung, Jesse T. Beasley, Luke Farrell, Enzo Lombi, Casey Doolette, Elad Tako, Alexander A. T. Johnson

## Abstract

Fortification of wheat flour is a commonly used practice to deliver essential micronutrients such as iron (Fe) to humans, however, fortificants can impact product quality and may not be absorbed by the human body. Soy flour, used as an improver in commercial breadmaking, contains phytonutrients that influence Fe absorption and may serve as an alternative fortificant. However, its effect on Fe nutrition remains unexplored. We evaluated quality and nutrition of white bread containing 1% (industry control), 2%, 4%, 5%, 8% and 12% soy flour and discovered that incorporation at 8% and 12% produced harder and darker loaves. X-ray absorption spectroscopy indicated that Fe speciation differed between flours and bread but was unaffected by soy flour enrichment. Dominant Fe speciation in bread was Fe chelated to histidine-like amino acids, while in constituent wheat and soy flours it was predominantly Fe chelated to phytate (associated with low bioavailability). Mass spectrometry and *in vitro* digestion revealed that 2% and 5% soy flour enriched breads had up to 517% more nicotianamine and 32% increased Fe bioaccessibility than the control. In the *in vivo* intraamniotic chicken (*Gallus gallus*) model, extracts of 1%, 2% and 5% soy breads did not alter Fe status, but 5% soy bread increased intestinal villi surface area by 62%, and cecal abundance of relative *Bifidobacterium* decreased by 35% to the control. This study has identified both benefits and limitations for the utilization of soy flour in commercial breadmaking, with moderate enrichment (2-5%) showing promise to improve Fe bioaccessibility.

## 1. Introduction

Iron (Fe) deficiency affects over two billion people worldwide and causes a range of disorders including Fe-deficiency anemia, impaired cognition and reduced productivity (Lee et al., 2025; M. Wang et al., 2022). Two strategies are widely employed to address human Fe deficiency: supplementation, typically administered as high-dose oral pills or liquid infusions, and fortification, commonly implemented through carbohydrate-rich staple foods. While Fe supplementation is effective in enhancing Fe nutritional status, high doses of unabsorbed Fe reaching the intestinal lumen can generate reactive oxygen species and disrupt gut microbiota, promoting pathogenic growth, dysbiosis, inflammation, and impaired barrier function (Malesza et al., 2022; Bloor et al., 2021; WHO, 2016; Kortman et al., 2014). Clinical studies have reported adverse gastrointestinal symptoms including abdominal pain, nausea, constipation, and diarrhea associated with oral Fe supplementation (Kortman et al., 2014; Loveikyte et al., 2023; Malesza et al., 2022). Fortification of food with Fe, delivers smaller doses of Fe that are more evenly distributed and, therefore, is less likely to cause gastrointestinal side effects. However, its effectiveness depends on the form of fortificant used and the properties of the food matrix it is delivered in. Some fortificants such as ferrous sulfate (FeSO ) are prone to oxidation which reduces Fe bioavailability and produces metallic off-flavors and discoloration that can lower consumer acceptance (R. Hurrell, 2002; Lim & Lawless, 2006). National Fe fortification programs have resulted in marked declines in human Fe deficiency anemia, including in Costa Rica and Chile where wheat flour fortification is mandatory (Faber et al., 2005; Field et al., 2021; Martorell et al., 2015) and in India where large-scale rice fortification trials have improved hemoglobin and reduced anemia in schoolchildren (Helmyati et al., 2025). Meta-analyses further show that well-implemented food fortification programs reduce human Fe deficiency anemia prevalence by ∼25–30% and Fe deficiency by up to 50% (R. Hurrell & Egli, 2010; Pachón et al., 2015).

Wheat is widely consumed in the form of bread, making it a key vehicle for Fe fortification and an important contributor to population-level Fe intake (R. Hurrell & Egli, 2010; Lee et al., 2025). As of 2024, more than 85 countries have mandated Fe fortification of wheat flour (Food fortification Initiative, 2024) . Bread improvers are routinely added to white bread formulations to optimize dough handling, crumb structure and loaf volume. Defatted soy flour, which contains transglutaminase enzymes that catalyze protein cross-linking and strengthen the gluten network, is often used as a carrier flour in commercial white bread improvers (Larré et al., 2000; Motoki & Seguro, 1998). Soy flour has a diverse nutritional profile that extends well beyond its role as a structural enhancer in white bread formulations; it is a rich source of high-quality protein, essential amino acids, phytochemicals and micronutrients including Fe (Alghamdi et al., 2018; Ha et al., 2025). Soy flour is particularly rich in nicotianamine (NA) and contains up to 180 µg/g dry weight NA (Nozoye et al., 2014). Nicotianamine is a plant-derived metal chelator that regulates plant Fe and Zn homeostasis and serves as a precursor to 2′-deoxymugineic acid (DMA), a phytosiderophore involved in root Fe acquisition in grasses (Andresen et al., 2018; Banakar et al., 2019; Ariga et al., 2014). Nicotianamine and DMA-enriched flours have been shown to increase Fe absorption in Caco-2 cells, an *in vitro* human intestinal epithelial cell model commonly used to study nutrient uptake and bioavailability (Beasley et al., 2020; Eagling et al., 2014; Zheng et al., 2010). This effect has also been observed *in vivo*, where NA-enriched rice enhanced Fe status in mice (Lee et al., 2012a). Soy flour also rich in phytonutrients that can significantly impair mineral absorption such as phytate. Multiple studies have shown that legumes such as soy and soy products can contain concentrations in the range of 1-2% dry weights (Asad et al., 2026; Karkle & Beleia, 2009; Njoroge et al., 2026; X. Wang et al., 2015) . Soy flour proteins glycinin and β-conglycinin, as well as other histidine- and cysteine-rich peptides, may further influence Fe solubility and transport (Asad et al., 2026; Lv et al., 2009). Therefore, the net effect of utilizing soy flour as a method to improve Fe nutrition remains poorly understood.

The oxidation state and coordination environment of Fe are key determinants of Fe solubility and intestinal absorption (Conrad & Umbreit, 2000; Lane et al., 2015), yet most fortification studies have not assessed these molecular-level interactions (Lynch & Cook, 2019). X-ray absorption spectroscopy (XAS) provides direct information on Fe oxidation states and ligand coordination but until now has not been used for white bread analysis (Beck & Vandenberg, 2010; Shokoufi et al., 2017). Furthermore, the biological relevance of Fe speciation in white bread matrices has not been explored *in vivo*. The broiler chicken (*Gallus gallus*) intra-amniotic model is a frequently used *in vivo* approach to investigate the absorption, metabolism, and bioavailability of dietary trace nutrients (Beasley et al., 2020b; Reed et al., 2017; Warkentin et al., 2020) as well as the effect of plant bioactives on intestinal health and the gut microbiome (Agarwal, Kolba, Jung, et al., 2022; Mishima et al., 2023; Tako & Glahn, 2012). Humans and chickens use similar molecular mechanisms to absorb Fe from food, including the *PAT1* transporter which absorbs NA-chelated Fe from the intestine (Murata et al. 2021), and chicken trials are therefore considered as a reliable and efficient proxy for human digestion of Fe.

In this study, we formulated a series of white breads containing a range of soy flour concentrations and evaluated bread quality, NA concentration, and *in vitro* Fe bioaccessibility. We employed XAS to characterize Fe speciation in several of the white bread formulations, as well as their constituent wheat and soy flours, and utilized the broiler chicken intra-amniotic model to examine the effect of white bread soy flour enrichment on intestinal functionality, morphology, and microbiome composition. This integrated chemical and biological approach enabled us to connect Fe speciation in the white bread matrix with *in vivo* physiological outcomes and provide new insights into the effects of soy flour enrichment of white bread.

## 2. Materials and Methods

### 2.1 Bread making and bread quality analyses

Six white bread formulations were prepared at the Bakers Delight® test facility (Camberwell, Victoria, Australia) using the White Block (WB1) loaf® recipe (**Supplementary table S1**). All white breads contained a baseline inclusion of 1% soy flour, with additional soy flour added to achieve final inclusion levels of 2%, 4%, 5%, 8%, and 12% (w/w). These formulations are referred to as WB2, WB4, WB5, WB8, and WB12, respectively, with WB1 indicating the industry control. Slice hardness, an indicator of crumb firmness, was measured on six slices per loaf using a Texture Analyzer (TA.XTPlus 100, Texture Technologies Corp.) on the day of baking (Day 0), and subsequently at 4- and 7-days post-baking. Slice height (cm) was recorded one day post-baking (Day 1) using a calibrated ruler. Crumb color was quantified on the same day using a portable color sensor (Nix Mini 3, Nix Sensor Ltd.), with values expressed in standard colorimetric units.

### 2.2 Bread Sample Preparation for Fe bioaccesibility analyses and intra-amniotic administration

Three soy-enriched bread recipes (WB1, WB2 and WB5) were selected for Fe bioavailability analysis. Bread slices from these selected soy flour enriched white breads were freeze-dried using a lab grade freeze-drier (Lab 10N60C Vacuum Freeze Dryer Household Intelligent High-Efficiency Vacuum Pump) for four days before grinding (60 seconds, 25,000 rpm) into a fine powder using a tube-mill (Tube Mill Control, IKA, Staufen, Germany). Intra-amniotic solutions were prepared as formerly described with modifications (Agrizzi Verediano, Stampini Duarte Martino, et al., 2022; X. Wang et al., 2019). Bread samples were dispersed in distilled water (50 g/L) and incubated at 60 for 1 hour. Samples were then filtered to remove particulate matter and centrifuged (12,000 x g, 10min). The supernatant was collected and freeze-dried to yield powered samples for INFOGEST 2.0 digestion and intra-amniotic administration.

### 2.3 Quantification of Nicotianamine

Quantification of 9-fluorenylmethoxycarbonyl chloride (FMOC-Cl) derivatized nicotianamine (NA) was performed via Reversed-Phase Liquid Chromatography-Mass Spectrometry (LC-MS) on a 1290 Infinity II and 6490 Triple Quadrupole LC-MS system (Agilent Technologies Inc., Santa Clara, CA, USA) as previously described (Beasley et al., 2022). Briefly, sequential methanol (100%) and deionized water (18 MΩ) extractions of pulverized white bread flour (25 mg) were combined and derivatized with fresh FMOC-Cl solutions (50 mm, 40 µl). After incubation (60°C, 700 rpm, 15 min), the derivatization reaction was quenched by adding formic acid (FA; pH = 4, 5%, 8.9 µl) and run through a Zorbax Eclipse XDB-C18 Rapid Resolution HS 2.1 × 100 mm, 1.8 µm particle size column (Agilent Technologies Inc.) using aqueous (0.1% v/v FA in distilled water) and organic (0.1% v/v FA in acetonitrile) mobile phases and NA quantified using a 0.075 µM – 75 µM stock calibration set (Toronto Research Chemicals, Toronto, ON, Canada).

### 2.4 In-vitro digestion of white bread samples using INFOGEST 2.0 digestion model

Static INFOGEST 2.0 *in vitro* digestion model was employed to simulate the human digestive process for white bread samples in three digestive phases: oral phase, gastric phase, and small intestinal phase, as previously described (Brodkorb et al., 2019; Minekus et al., 2014) . Simulated salivary fluid (SSF), simulated gastric fluid (SGF), and simulated intestinal fluid (SIF) were prepared using electrolyte stock solutions of KCl, KH_2_PO_4_, NaCl, MgCl_2_(H_2_O)_6_, (NH_4_)_2_CO_3_ and CaCl_2_(H_2_O)_2_ (**Supplementary tables S2, S3 and S4**).

#### 2.4.1 Oral phase digestion

Bread powder (1 g) was mixed with distilled water (0.5 mL) to prepare 3 x 1.5 g swallowable boluses, and all phases of digestion occurred simultaneously. For the oral phase, SSF (1.5 mL, pH 7.0) was added to a bolus and pH adjusted to 7.0, prior to the addition of human salivary α-amylase (Sigma Aldrich A655; for a final concentration of 75 U/mL) and incubation (2 minutes, 200 rpm, 37 ). All oral digestates were centrifuged (15 minutes; 4000 rpm) twice to obtain a clear supernatant and were snap frozen in liquid nitrogen and stored at -80 prior to analysis.

#### 2.4.2 Gastric phase digestion

Following completion of the oral phase, samples for the gastric phase were combined with SGF (3.2 mL, pH 3.0) and pH of the mixture was adjusted to 3.0 using HCl (4M), prior to the addition of pepsin (Sigma Aldrich P6887; for a final concentration of 2000 U/mL) and incubation (2 hours, 200 rpm, 37 ). Post-incubation, the pH was raised to 7.0 using NaOH (8M). All gastric digestates were centrifuged (15 minutes; 4000 rpm) twice to obtain a clear supernatant and were snap frozen in liquid nitrogen and stored at -80 prior to analysis.

#### 2.4.3 Intestinal phase digestion

Following completion of the gastric phase, samples for the intestinal phase were combined with SIF (4.4 mL, pH 7.0) and pH of the mixture was adjusted to 7.0 using NaOH (8M), prior to addition of pancreatin (Thermo Fisher J62162; for a final concentration of 100 U/mg) and bovine bile solution (Sigma Aldrich B3883; for a final concentration of 10 mM). Additional 0.2 mL human salivary α-amylase (Sigma Aldrich A655; for a final concentration of 75 U/mL) was added during the intestinal phase digestion to account for white bread samples’ high starch concentration, prior to incubation (2 hours, 200 rpm, 37 ) as recommended. All intestinal digestates were centrifuged (15 minutes; 4000 rpm) twice to obtain a clear supernatant and were snap frozen in liquid nitrogen and stored at -80 prior to analysis.

### 2.5 Bioaccessibility analysis of white bread samples

Iron concentrations were determined using inductively coupled plasma -optical emission spectroscopy (ICP-OES) at the TrACEES Platform (University of Melbourne) on a PerkinElmer 8300 DV ICP-OES (Syngistix v3.0). White bread flour was first digested by microwave-assisted hydrogen peroxide digestion (MA-HPD) with the addition of 1 mL HNO (70% v/v), and the resulting digests were analysed by ICP-OES. Oral, gastric and intestinal supernatants were defrosted, homogenised and acidified with nitric acid (2% v/v) before analysis. Random and targeted repeat analysis was performed to provide confidence in results. Multiple emission lines were monitored to check for spectral interference in both the flour digests and the digested bread samples. All Fe concentrations (mg/L in supernatants; mg/kg in flour)) were standardised (mg Fe/kg sample) before calculating bioaccessibility.

Bioaccessibility of Fe was calculated at each digestive phase (oral, gastric, and intestinal) as a percentage of Fe concentration present in the supernatants relative to total Fe concentration in white bread, to represent the proportion of Fe that can be absorbed during each phase of digestion using the following formula:

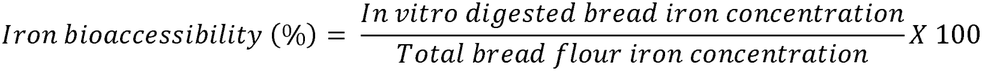

### 2.6 Iron speciation by X-ray absorption spectroscopy

X-ray Absorption Spectroscopy (XAS) was performed at the Australian Synchrotron to determine Fe speciation in white bread samples, wheat flour, and soy flour. The analyzed samples included three white bread recipes (WB1, WB3 and WB5) as well as the constituent wheat and soy flours used for breadmaking. X-ray absorption Near Edge Structure (XANES) spectra were collected at the Fe K-edge in fluorescence mode using a 100-element solid-state detector. The samples were mounted in a cryostat sample holder (maintained at ca. 12 K, liquid helium) to hinder beam-induced artifacts. Eight Fe standards, Fe(III)- and Fe(II)-Histidine, Fe(III)- and Fe(II)-Nicotiamaine, Fe(III)- and Fe(II)-Cysteine, Fe(III)-Phytate, Fe(III)-Deoxymugenic acid, were prepared and measured alongside flour and bread samples.

Data processing and analysis were performed using the ATHENA software package. The spectra were normalized and background-subtracted following standard procedures. Linear combination fitting (LCF) was employed to quantify the relative proportions of different Fe species in each sample, using the measured standards as references.

### 2.7 Chicken intra-amniotic analyses

Cornish-cross fertile broiler chicken eggs (*n* = 50) were obtained from a commercial hatchery – Moyer’s chicks, Quakertown, PA, USA. All animal protocols were approved by Cornell University’s Institutional Animal Care and Use Committee according to ethic approval code 2020-0077. The fertile eggs were incubated under constant optimal temperature and humidity in a hatchery at the Cornell University poultry farm. Egg viability was verified by classical candling (Crosta et al., 2016) on day 17. Viable eggs were randomly distributed into the following eight treatment groups (*n* = 10): non-injected (NI), 18 MΩ H_2_O (H_2_O), WB1, WB2 and WB5.

The white bread samples were diluted with 18 MΩ H_2_O to obtain 5% extracts and ensure the osmolarity value for all injection samples was less than 320 Osm. Intra-amniotic treatment solution (1 mL) was injected with a 21-gauge needle into the amniotic fluid, identified by candling. Following injection, the injection site was sealed with cellophane tape. Eggs were placed in hatching baskets for each treatment and equal representation at each incubator location. On day 21, hatchlings (*n* = 39) were euthanized by CO_2_ exposure, and the liver, duodenum, and cecum were collected and preserved at -20 until subsequent analysis.

### 2.8 Liver Fe and Zn concentration analysis

Fe and Zn concentration analysis was completed with liver tissue samples (100 mg) and quantified using standard protocols and an ICP-OES (Armah et al., 2024; Jackson et al., 2023).

### 2.9 Real-time polymerase chain reaction (RT-PCR) analysis

Total RNA was extracted from 30 mg of homogenized liver and duodenal specimen in β-Mercaptoethanol using the Qiagen RNeasy Mini Kit (Qiagen, Valencia, CA, USA) according to the manufacturer’s instructions. All samples were kept at -20 for further analysis. The extracted RNA was reverse transcribed in 20 µL reactions using the Improm-II Reverse Transcriptase Kit (Promega, Madison, WI, USA) as previously described (Martino et al., 2020a). Primers (**Supplementary table S5**) specific to epithelial metal transporters and brush border membrane functionality were designed using the Real-Time Primer Design Tool software (IDT DNA, Coralvilla, IA, USA) against gene sequences extracted from the GenBank database. Primers specific to the *Gallus gallus* 18S rRNA were used as a housekeeping reference gene. Primer specificity was validated using BLAST searches within the *Gallus gallus* genome from the National Center for Biotechnology Information (NCBI). Quantification of each transcript was performed using 10 µL reactions comprised of cDNA, primers, and SsoAdvanced Universal SYBR^®^ Green Supermix (BioRad, Hercules, CA, USA). Amplification of the samples was performed using the Bio-Rad CFX96 Touch and relative mRNA was calculated using the efficiency-corrected Ct method with normalization performed against the 18S rRNA reference gene. Primer efficiencies were determined for each gene, and normalized expressions were directly compared across all treatment groups.

### 2.10 Intestinal microbial samples DNA isolation

Microbial sampling protocols were conducted as previously reported (Cheng et al., 2022; Martino et al., 2020b). Briefly, the cecum concentrations were weighed and placed in 15 mL tubes with PBS (pH 7.4) and glass beads (4-mm diameter). The samples were vortexed (3min) and centrifuged (1,000 x g, 5min). The collected supernatant was centrifuged (4,000 x g, 10min), and the pellet was washed with PBS. All samples were kept frozen (-20 ) until DNA extraction. DNA purification of the pellet was completed according to the Wizard Genomic DNA purification kit manufacture’s protocol (Promega Corp., Madison, WI, USA).

### 2.11 Primer design and PCR amplification of bacterial 16S rDNA

Species-specific primers that amplify 16S rRNA genes in *Lactobacillus*, *Bifidobacterium*, *Clostridium* and *E. coli* species and universal primers that non-specifically amplify rRNA genes from all bacterial species were previously designed (Zhu et al., 2002). Species-specific and universal primers were used to amplify DNA previously extracted from the cecum samples. The PCR products were then separated by gel electrophoresis and quantified using the Quantity One 1-D analysis software (Bio-Rad, Hercules, CA, USA). Relative abundance of each bacterial population in the cecum was calculated by normalizing the brightness intensity of species-specific amplicons against the universal amplicons.

### 2.12 Histomorphological Assessment

On the day of hatch, proximal duodenal tissues were isolated and immediately stored in room temperature 4% (v/v) buffered formaldehyde (Agrizzi Verediano, Agarwal, et al., 2022; Jackson et al., 2022; Martino et al., 2020b; Tako et al., 2005). Afterwards, the specimens were sliced (5 µM), placed on glass slides and duodenal sections were deparaffinized in xylene, rehydrated in graded alcohol, and stained (Alcian Blue/Periodic acid-Schiff). Histomorphological parameters were measured using light microscopy and the EPIX XCAP software (Standard version, Olympus, Waltham, MA, USA). The measured parameters included villus surface area, crypt depth, villus and crypt goblet cell number, diameter, and type, and Paneth cell number and diameter. For each treatment group, three biological samples (*n* = *3*) and four intestinal segments for each sample were evaluated. Villi, crypts, and cell measurements and counts were performed by selecting ten of each at random per segment. Villus surface area was calculated using the following equation:

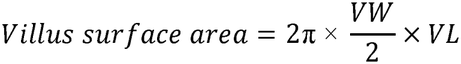

whereby *VW* is the average of three villus width measurements, and *VL* is the villus length.

### 2.13 Statistical Analysis

Values are reported as the means ± standard error mean (SEM) in this paper. Normal distribution and equal variance were assessed using the Shapiro-Wilk test. One-way analysis of variance (ANOVA) with Tukey post-hoc test was used to determine significance (*p* < 0.05) for normally distributed data. Kruskal Wallace with Dunn’s post-hoc test (*p* < 0.05) was applied to non-normally distributed data. Data was processed using GraphPad Prism (version 8.0) and R Studio (version 2022.12).

## 3. Results

### 3.1 Bread quality

**Table 1** reports slice hardness and colour values, qualities that are directly linked with consumer acceptability, for the six white bread recipes. On day 0, WB8 was hardest amongst all white bread formulations, and WB12 had the lowest L (lightness), R (redness), G (greenness) and B (blueness) values and highest b (yellowness) values. These results demonstrate that WB8 was 17% harder (*p* = 0.003) and WB12 was 11% darker (*p* < 0.001) than the industry control WB1. Since WB8 and WB12 deviated most from the industry control WB1, we excluded these white bread formulations from further analysis and selected WB1, WB2 and WB5 for downstream analyses.

**Table 1.**
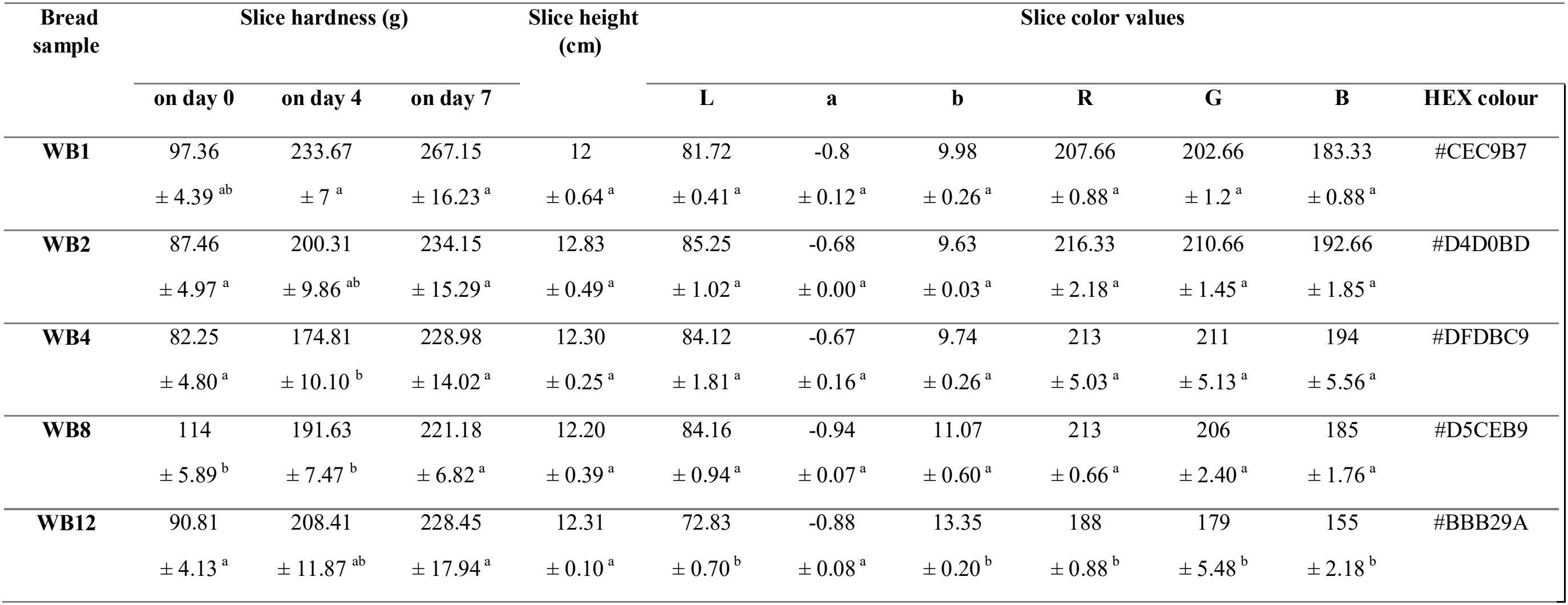
Slice hardness measured on day 0, 4 and 7 from baking, slice height and color of WB1 (1% soy incorporated industry control), WB2 (2% soy enriched), WB4 (4% soy enriched), WB8 (8% soy enriched) and WB12 (12% soy enriched) breads. Values are represented as mean ± standard error of slice hardness (n = 6), slice height (n = 3) and slice color (n = 3). Values that do not share a letter (a, b, or c) in the same column are statistically different as determined by a one-way ANOVA (p values < 0.05) with Tukey’s HSD test used to compare between sample.

| **Bread sample** | **Slice hardness (g)** |  |  | **Slice height (cm)** | **Slice color values** |  |  |  |  |  |  |
|  | **on day 0** | **on day 4** | **on day 7** |  | **L** | **a** | **b** | **R** | **G** | **B** | **HEX colour** |
|---|---|---|---|---|---|---|---|---|---|---|---|
| **WB1** | 97.36<br>± 4.39<sup>ab</sup> | 233.67<br>± 7<sup>a</sup> | 267.15<br>± 16.23<sup>a</sup> | 12<br>± 0.64<sup>a</sup> | 81.72<br>± 0.41<sup>a</sup> | -0.8<br>± 0.12<sup>a</sup> | 9.98<br>± 0.26<sup>a</sup> | 207.66<br>± 0.88<sup>a</sup> | 202.66<br>± 1.2<sup>a</sup> | 183.33<br>± 0.88<sup>a</sup> | #CEC9B7 |
| **WB2** | 87.46<br>± 4.97<sup>a</sup> | 200.31<br>± 9.86<sup>ab</sup> | 234.15<br>± 15.29<sup>a</sup> | 12.83<br>± 0.49<sup>a</sup> | 85.25<br>± 1.02<sup>a</sup> | -0.68<br>± 0.00<sup>a</sup> | 9.63<br>± 0.03<sup>a</sup> | 216.33<br>± 2.18<sup>a</sup> | 210.66<br>± 1.45<sup>a</sup> | 192.66<br>± 1.85<sup>a</sup> | #D4D0BD |
| **WB4** | 82.25<br>± 4.80<sup>a</sup> | 174.81<br>± 10.10<sup>b</sup> | 228.98<br>± 14.02<sup>a</sup> | 12.30<br>± 0.25<sup>a</sup> | 84.12<br>± 1.81<sup>a</sup> | -0.67<br>± 0.16<sup>a</sup> | 9.74<br>± 0.26<sup>a</sup> | 213<br>± 5.03<sup>a</sup> | 211<br>± 5.13<sup>a</sup> | 194<br>± 5.56<sup>a</sup> | #DFDBC9 |
| **WB8** | 114<br>± 5.89<sup>b</sup> | 191.63<br>± 7.47<sup>b</sup> | 221.18<br>± 6.82<sup>a</sup> | 12.20<br>± 0.39<sup>a</sup> | 84.16<br>± 0.94<sup>a</sup> | -0.94<br>± 0.07<sup>a</sup> | 11.07<br>± 0.60<sup>a</sup> | 213<br>± 0.66<sup>a</sup> | 206<br>± 2.40<sup>a</sup> | 185<br>± 1.76<sup>a</sup> | #D5CEB9 |
| **WB12** | 90.81<br>± 4.13<sup>a</sup> | 208.41<br>± 11.87<sup>ab</sup> | 228.45<br>± 17.94<sup>a</sup> | 12.31<br>± 0.10<sup>a</sup> | 72.83<br>± 0.70<sup>b</sup> | -0.88<br>± 0.08<sup>a</sup> | 13.35<br>± 0.20<sup>b</sup> | 188<br>± 0.88<sup>b</sup> | 179<br>± 5.48<sup>b</sup> | 155<br>± 2.18<sup>b</sup> | #BBB29A |

### 3.2 NA concentration and bread Fe concentration

**Figure 1** shows white bread NA and Fe concentrations for WB1, WB2 and WB5 white breads. The NA concentration of WB2 was 149% higher (*p* = 0.005) and WB5 was 517% higher (*p* = 0.001) than WB1. Bread Fe concentrations did not significantly differ between the white breads.

**Figure 1.**
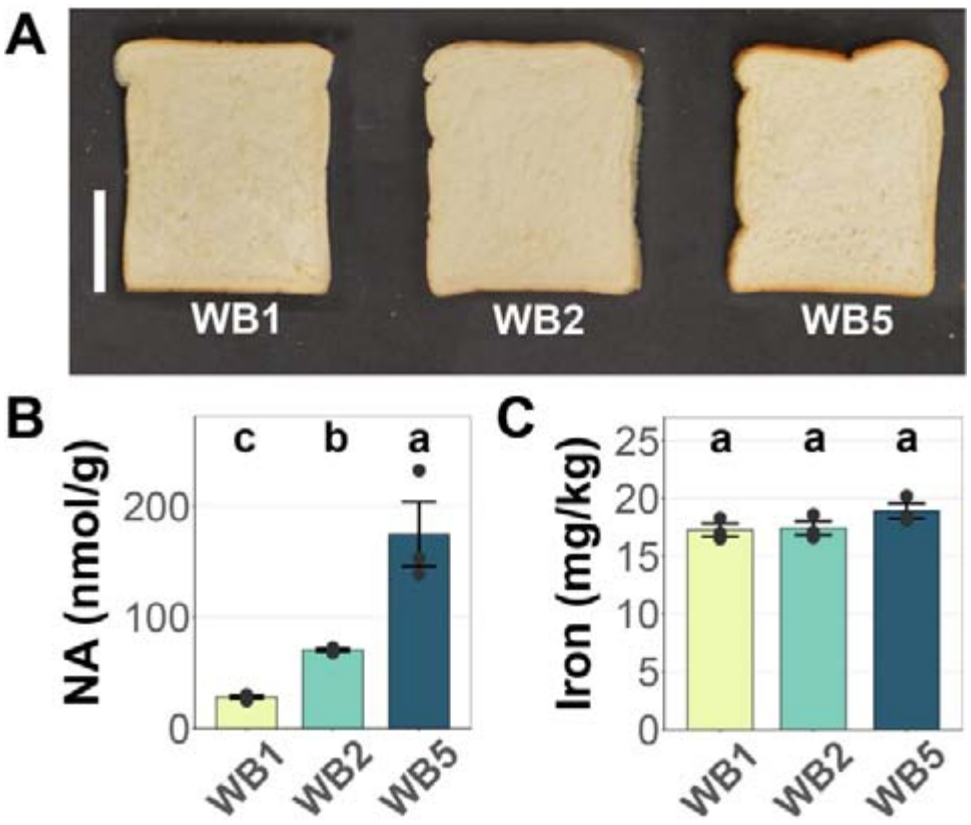
Visual and quantitative comparison of WB1 (1% soy incorporated industry control), WB2 (2% soy enriched), and WB5 (5% soy enriched) breads. **(A)** Crumb structure images with a scale bar (5 cm). Bread **(B)** nicotianamine (NA) concentration (nmol/g) and **(C)** iron concentration (mg/kg) of WB1, WB2 and WB5 breads. Bars represent mean ± SEM (n = 3). Different letters (a, b, c) indicate statistically significant differences (p < 0.05) as determined by one-way ANOVA with Tukey’s HSD test.

### 3.3 Iron speciation by X-ray absorption spectroscopy

**Figure 2** shows the Fe K-edge XANES spectra of the standards (Figure 2a) and of white bread, wheat flour, and soy flour (Figure 2b). The linear combination fitting (LCF) results are also presented (Figure 2b, c). In wheat flour, the large shoulder after the white line peak is characteristic of Fe(III) bound to phytic acid and, in fact, the LCF showed that Fe(III)-Phy was the dominant species (77.1 ± 0.8%), alongside Fe(III)-NA (8.5 ± 1.8%) and Fe(III)-His (18.5 ± 1.8%), with an R-factor of 0.0022. Similarly in soy flour, Fe(III)-Phy was the dominant species (58.2 ± 0.9%), while Fe(II)-Cys accounted for 17.4 ± 1.6% and Fe(III)-His accounted for 17.7 ± 0.9%, with the lowest R-factor (0.0017). **Figure 2** also shows that unlike flour samples, Fe(III) bound to a histidine-like environment dominated the spectra in all white bread samples. In the WB1 sample, Fe(III)-His was the dominant species, accounting for 80.5 ± 1.7% of the total Fe, with smaller contributions from Fe(III)-DMA (11.6 ± 5.2%). The WB2 treatment Fe(III)-His (72.5 ± 1.8%) again dominated followed by Fe(III)-Phy (14.4 ± 1.6%), with Fe(III)-DMA accounting for 15.2 ± 6.2%. This treatment produced the lowest R-factor (0.0012), indicating the best model fit. In the WB5 sample, Fe(III)-His accounted for 79.7 ± 1.8%, while Fe(III)-DMA (11.1 ± 3.3%) remained comparable to the baseline, with a slightly elevated R-factor (0.0041).

**Figure 2.**
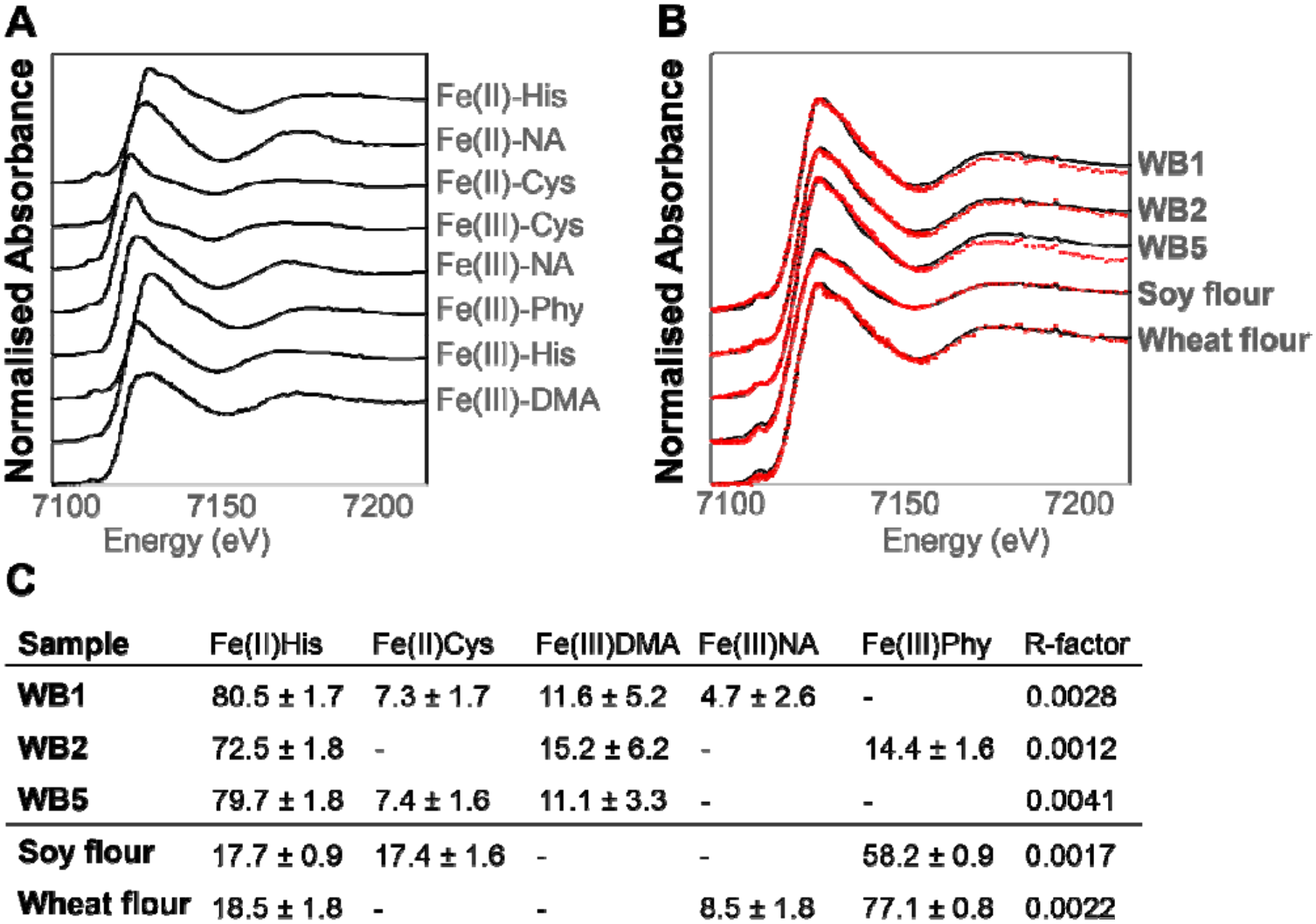
Iron K-edge XANES spectra of **(A)** eight Fe-chelating standards (Fe(III)- and Fe(II)-Histidine, Fe(III)- and Fe(II)-Nicotiamaine, Fe(III)- and Fe(II)-Cysteine, Fe(III)-Phytate, Fe(III)-Deoxymugenic acid), **(B)** WB1 (1% soy incorporated industry control), WB2 (2% soy enriched), WB5 (5% soy enriched) breads, soy flour and wheat flour (experimental data are in red and LCF curves in black) and **(C)** LCF values showing the relative contributions (in %) of Fe-chelating standards to WB1, WB2, WB5, soy and wheat flour samples, alongside R-factor values.

### 3.4 In-vitro Fe bioaccessibility

**Figure 3** shows in-vitro Fe bioaccessibility measured using the INFOGEST 2.0 model across three digestion phases (oral phase, gastric phase and intestinal phase). At the intestinal phase, WB2 had 26% higher (*p* < 0.003) and WB5 had 32% higher (*p* < 0.001) Fe bioaccessibility compared to WB1.

**Figure 3.**
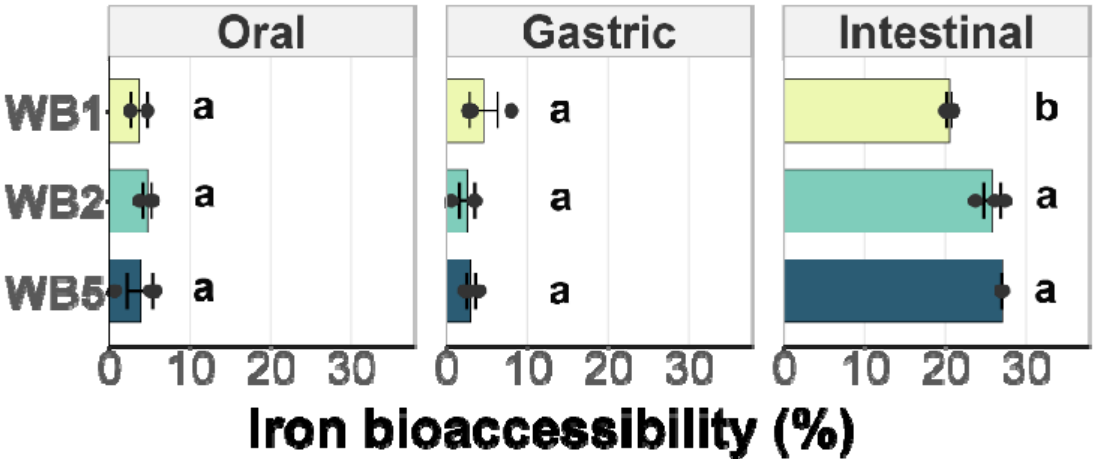
Iron bioaccessibility (%) at oral, gastric and intestinal in vitro INFOGEST digestion phases of WB1 (1% soy incorporated industry control), WB2 (2% soy enriched), and WB5 (5% soy enriched) breads. Bars represent mean ± SEM (n = 3). Values that do not share a letter (a, b, or c) between samples at each digestion phase are statistically different as determined by a one-way ANOVA (p values < 0.05) with Tukey’s HSD test.

### 3.5 Bodyweight & Liver Fe and Zn Concentration

**Figure 4** shows chicken (*Gallus gallus*) bodyweight and liver Fe and Zn concentration. No significant differences were observed in chicken bodyweight, liver Fe and Zn concentration among WB1, WB2 and WB5 treatment groups.

**Figure 4.**
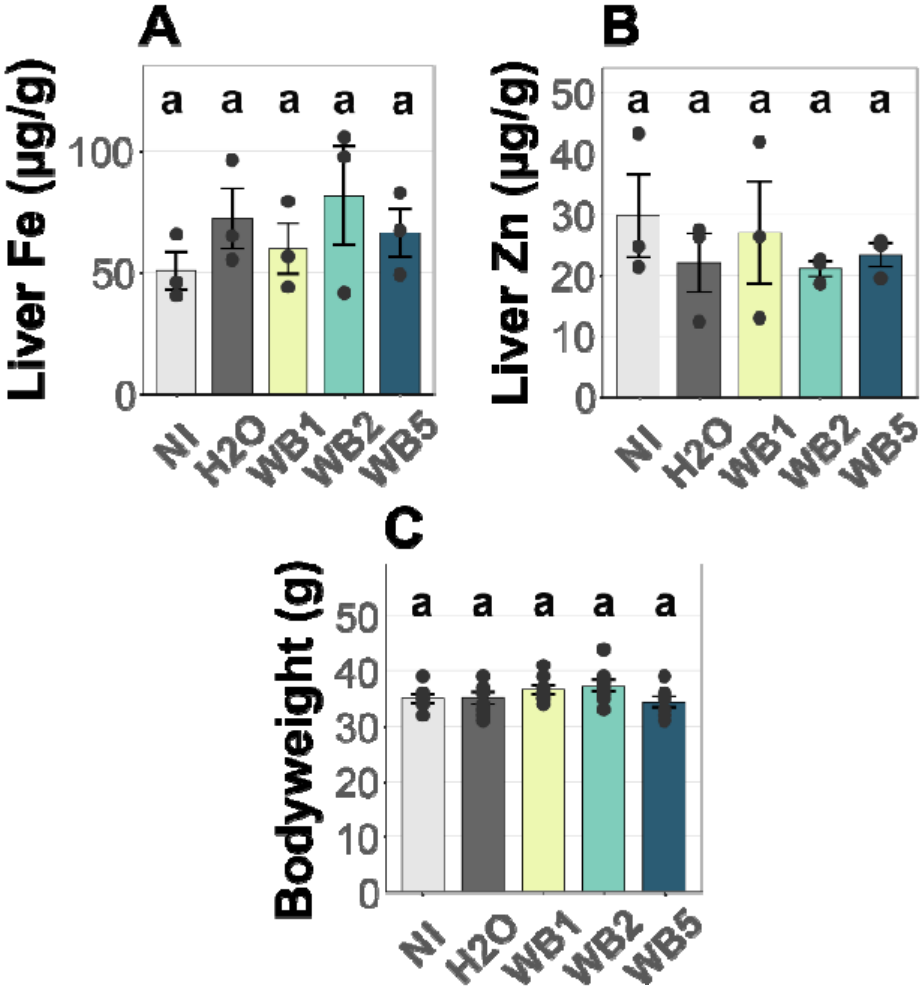
Effect of intra-amniotic administration of WB1 (1% soy incorporated industry control), WB2 (2% soy enriched), and WB5 (5% soy enriched) breads, NI (non-injected) and H_2_O (distilled water injected) on chicken hatchling **(A)** bodyweight (g), **(B)** liver Fe concentration and **(C)** liver Zn concentration (µg/g) collected after 21 days from hatching. Error bars represent mean ± SEM (n = 7-9 for bodyweight and n = 3 for liver Fe and Zn). Treatment groups that do not share the same letter are significantly different (p < 0.05) as determined by the Kruskal Wallis test with Dunn’s post-hoc test.

### 3.6 Relative mRNA Expression

#### 3.6.1 Fe and Zn-Related Genes

**Figure 5** shows the mRNA expression of duodenal Fe- and Zn-related genes (*PAT1*, *DMT1*, ferroportin, Δ6 desaturase, and ZNT1) in the enterocytes of developing eggs administered with soy enriched bread. Expression of ZNT1 mRNA was downregulated by 11% (*p* = 0.012) in WB2 administered groups and 12% (*p* = 0.001) in WB5 administered groups, relative to the WB1 industry control, however, these differences were insignificant compared to the NI and H_2_O controls. Expression of ferroportin mRNA was downregulated by 18% in WB2 administered groups and 15% in WB5 administered groups, relative to the WB1 industry control, however this result was not statistically different. Intra-amniotic administration of all WB groups compared to the H_2_O control decreased ferroportin mRNA expression in the enterocytes. Ferroportin expression was downregulated by up to 34% (*p* = 0.026) in WB2 administered groups and up to 31% (*p* = 0.008) in WB5 administered groups, relative to H_2_O control, indicating improved Fe status in enterocytes.

**Figure 5.**
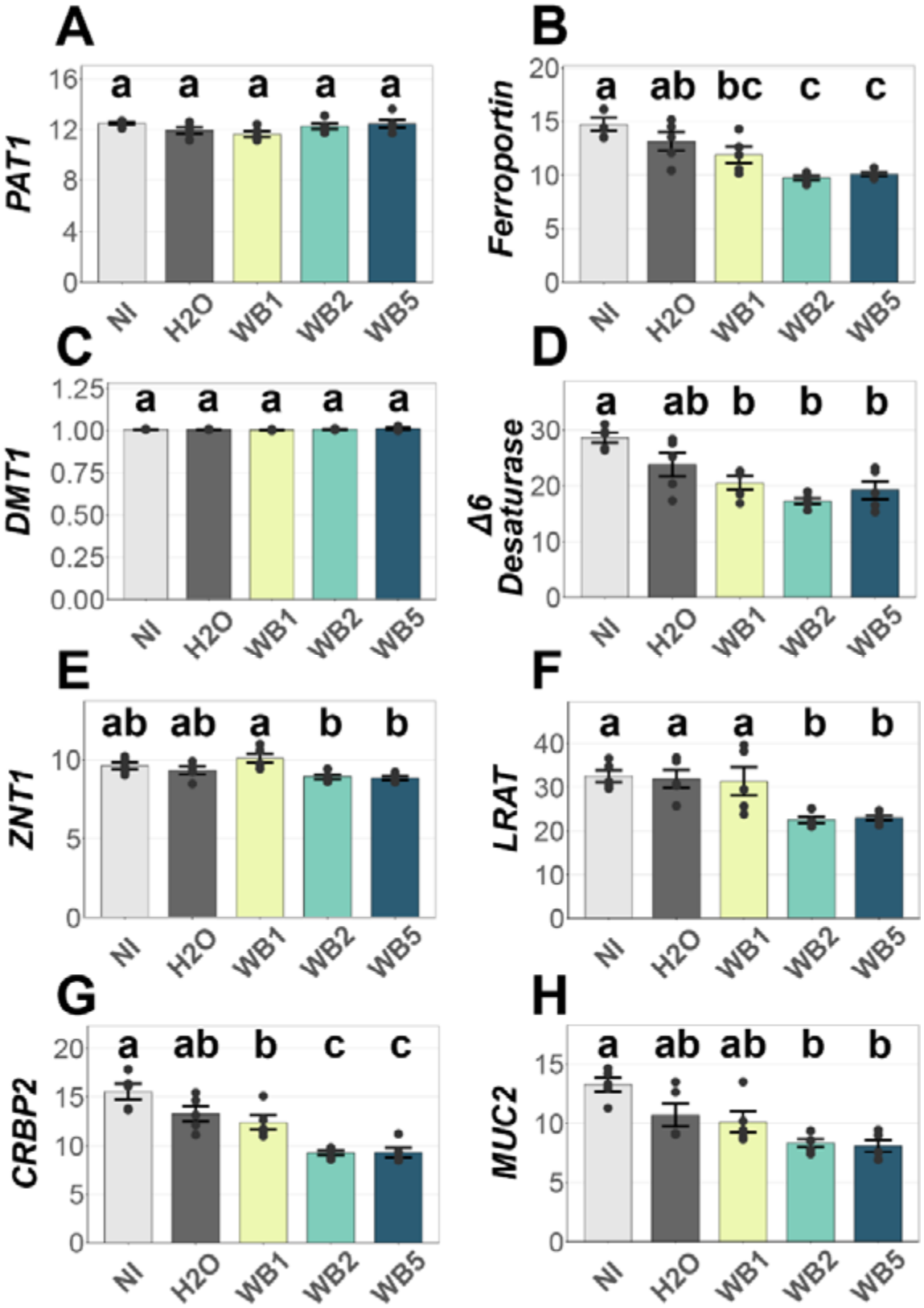
Effect of intra-amniotic administration of WB1 (1% soy incorporated industry control), WB2 (2% soy enriched), WB5 (5% soy enriched) breads, NI (non-injected) and H_2_O (distilled water injected) on relative gene expression of Fe-, Zn-, and vitamin A-related genes normalized against *18S rRNA* (*18S ribosomal RNA*). **(A)** *PAT1* (*proton-coupled amino acid transporter 1*). **(B)** *Ferroportin* (*Fe basolateral exporter*). **(C)** *DMT1* (*divalent metal transporter 1*; Fe apical transporter). **(D)** Δ*6 Desaturase* (fatty acid desaturase). **(E)** *ZNT1* (*zinc transporter 1*). **(F)** *LRAT* (*lecithin retinol acyltransferase*; vitamin A metabolism). **(G)** *CRBP2* (*cellular retinol-binding protein 2*; vitamin A absorption and transport). **(H)** *MUC2* (*mucin 2*; intestinal goblet cell marker). Error bars represent mean ± SEM (n = 5). Treatment groups that do not share the same letter are significantly different (p < 0.05) as determined by the Kruskal Wallis test with Dunn’s post-hoc test.

#### 3.6.2. Brush Border Membrane-Related Genes

**Figure 5** also shows the mRNA expression of duodenal brush border membrane related genes (CRBP2, LRAT and MUC2) in the enterocytes of developing eggs administered with soy enriched bread. Expression of CRBP2 mRNA was downregulated by 25% (*p* < 0.0001) in both WB2 and WB5 administered groups, relative to the WB1 industry control. Expression of LRAT mRNA was downregulated by 28% in WB2 administered groups and by 26% in WB5 administered groups, relative to the WB1 industry control. Intra-amniotic administration of all WB groups compared to the H_2_O control decreased CRBP2 and LRAT mRNA expression in the enterocytes. CRBP2 mRNA expression was downregulated by 30% in both WB2 and WB5 administered groups, compared to H_2_O control. Expression of LRAT mRNA was downregulated by 29% in WB2 administered groups and 28% in WB5 administered groups, compared to H_2_O control.

### 3.7 Duodenal Brush Border Membrane Morphology

**Figure 6** shows that no significant differences were observed in the Duodenal Brush Border Membrane Morphology of soy flour enriched bread administrated groups, except villi surface area. The villi surface area of WB5 administered groups was 62% greater (*p* < 0.001) than the WB1 industry control and 34% greater (*p* = 0.007) than the WB2 administered groups. Intra-amniotic administration of most WB groups compared to the H_2_O control increased villi surface area, crypt depth and paneth cell per crypt in the enterocytes. The villi surface area was 39% greater (*p* < 0.001) in WB2 administrated groups and 87% greater (*p* < 0.001) in WB5 administered groups, compared to the H_2_O control. The crypth depth was 30% greater (*p* < 0.001) in WB2 administrated groups and 25% greater (*p* = 0.015) in WB5 administered groups, compared to the H_2_O control. Paneth cell per crypt was 63% greater (*p* < 0.001) in the WB1 industry control, 59% greater (*p* < 0.001) in WB2 administrated groups and 77% greater (*p* < 0.001) in WB5 administered groups, compared to the H_2_O control.

**Figure 6.**
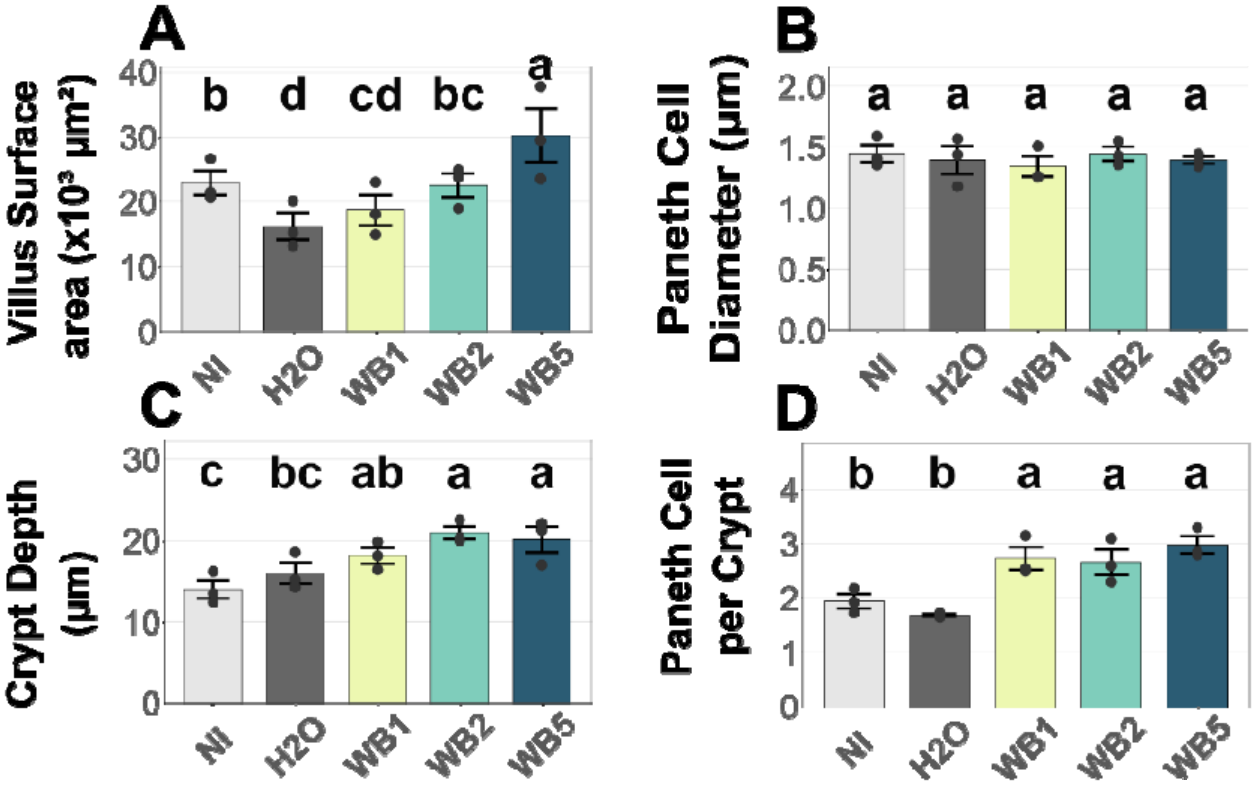
Effect of intra-amniotic administration of WB1 (1% soy incorporated industry control), WB2 (2% soy enriched), WB5 (5% soy enriched) breads, NI (non-injected) and H_2_O (distilled water injected) on chicken hatchling duodenal morphology collected after 21 days from hatching. **(A)** Villus surface area (×10³ µm²). **(B)** Paneth cell diameter (µm). **(C)** Crypt depth (µm). **(D)** Number of Paneth cells per crypt. Error bars represent mean ± SEM (n = 3). Treatment groups that do not share the same letter are significantly different (p < 0.05) as determined by the Kruskal Wallis test with Dunn’s post-hoc test.

### 3.8 Relative Cecal Bacterial Abundance

**Figure 7** shows the relative abundance of cecal bacteria in the developing eggs administered with soy enriched bread. *Bifidobacterium* abundance 27% lower (*p* < 0.001) in the WB2 administered groups and 35% lower (*p* < 0.001) in the WB5 administered groups compared to the WB1 industry control. *Clostridium* abundance was 23% lower (*p* = 0.0303) in the WB5 administered groups compared to the WB1 industry control. *L. plantarum* abundance was 58% lower (*p* = 0.007) in the WB2 administered groups and 54% lower (*p* < 0.001) in the WB5 administered groups compared to the WB1 industry control. However, WB2 and WB5 were comparable to the H_2_O control. The abundance of cecal *Bifidobacterium* was 24% lower (*p* < 0.001) in the WB1 industry control, 45% lower (*p* < 0.001) in WB2 administrated groups and 50% lower (*p* < 0.001) in WB5 administered groups, compared to the H_2_O control. The abundance of *L. plantarum* was 81% higher (*p* = 0.004) in WB1 industry, compared to the H_2_O control.

**Figure 7.**
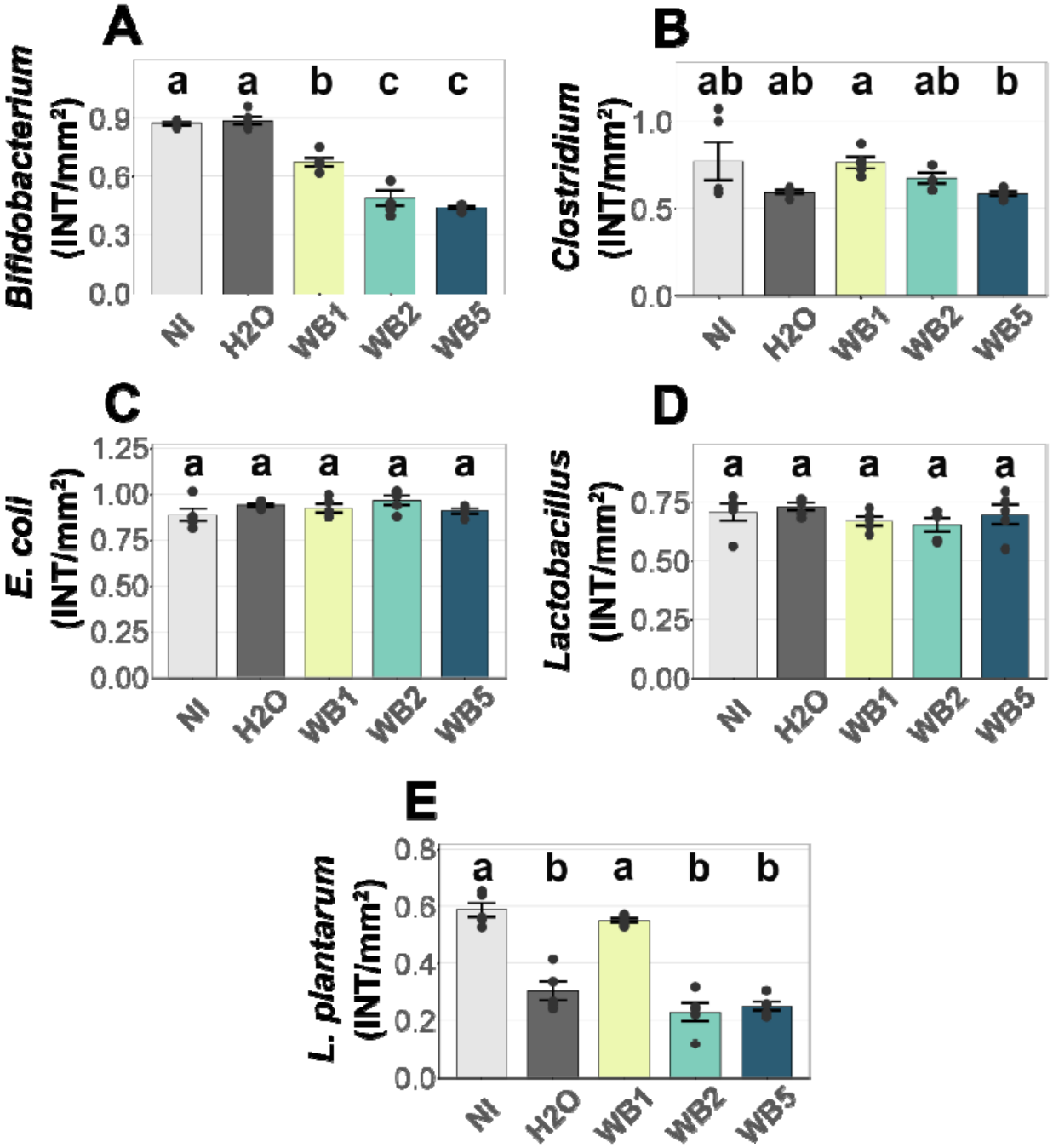
Effect of intra-amniotic administration of WB1 (1% soy incorporated industry control), WB2 (2% soy enriched), WB5 (5% soy enriched) breads, NI (non-injected) and H_2_O (distilled water injected) on cecal bacterial populations as intensity per unit area (INT/mm²). **(A)** *Bifidobacterium*. **(B)** *Clostridium*. **(C)** *E. coli*. **(D)** *Lactobacillus*. **(E)** *L. plantarum*. Error bars represent mean ± SEM (n = 3). Treatment groups that do not share the same letter are significantly different (p < 0.05) as determined by the Kruskal Wallis test with Dunn’s post-hoc test.

## 4. Discussion

### Slice hardness and crumb colour of 2% and 4% soy flour enriched breads were similar to the industry control

Soy flour proteins, enzymes and lipids can all influence bread slice hardness and crumb colour, which are important indicators of sensory quality and consumer acceptance (Han et al., 2025; Zhang et al., 2020a). We measured slice hardness and crumb colour in our bread series to determine the impact of increasing soy flour inclusion on these sensory qualities and to identify bread recipes that have sensory qualities closest to the industry control. On the day of baking, slice hardness was highest in 8% soy flour enriched breads (114 g resistance force) compared with 1%, 2%, 4%, and 12% soy flour enriched breads (82.25 to 97.36 g resistance force) (**Table 1**). The high contribution of soy proteins in the 8% incorporated soy flour bread likely disrupted gluten polymerization and led to a harder crumb structure. Soy proteins influence slice hardness by interacting with gluten development by forming disulfide bonds and non-covalent interactions (Han et al., 2025; Peng et al., 2023a; Yang et al., 2024; Zhang et al., 2020b). Previous studies show that harder crumb structures are generally less preferred by consumers (Doxastakis et al., 2002; Otegbayo et al., 2018; Ribotta et al., 2010a; Taghdir et al., 2017). The relatively lower hardness of 12% soy flour enriched bread compared to the 8% soy flour enriched bread could be explained by enhanced transglutaminase activity contributed by soy flour. The soy enzyme transglutaminase can catalyse gluten formation by accelerating cross-linkage reaction between lysine and glycine sidechains, leading to higher bread volume and water retention (Moradi et al., 2021; Redd et al., 2024). We hypothesize that higher transglutaminase activity may have overcome the hardening effects of elevated soy protein abundance leading to a softer bread crumb in the 12% compared to the 8% soy flour enriched breads. Confirmation of elevated transglutaminase activity and its effect on dough rheology in the 12% incorporated soy flour bread could be achieved using SDS-page, Mixolab, and DoughLAB analyses.

Crust colour in bread develops during baking, when reactions between reducing sugars and amino acids at the dough surface generate melanoidins, also known as the Maillard reaction (Helou et al., 2016; Hodge, 1953). Incorporation of soy proteins, lipids, and amino acids such as lysine can increase browning during baking (Peng et al., 2023a; Purlis, 2010; Sciarini et al., 2012). The crumb colour of 12% soy flour enriched bread led to a dull brown colour, in comparison to the 1% soy flour enriched bread, which was a creamy white colour (**Table 1**). Previous reports showed that breads with greater than 10% soy flour have excessive darkening of the crumb, which reduces consumer acceptability (Cabello-Olmo et al., 2023; Taghdir et al., 2017). Overall, our findings demonstrate that white breads enriched with 8% and 12% soy flour were harder or darker compared to the industry standard (1% soy incorporation) and therefore lower percentages (<8%) of soy incorporation in white bread will likely be preferred by consumers.

### Iron speciation shifts from predominantly ferric-bound phytate in wheat and soy flour to ferric-bound histidine in bread

The speciation of Fe has been extensively studied in wheat plants and grain (De Brier et al., 2016; Pongrac et al., 2020a, 2020b). However, the speciation of Fe in bread has not been previously reported. In our study, the dominant Fe species in wheat and soy flour was Fe(III)-phytate (77.1% and 58.2%, respectively), followed by Fe(III)-His (17.7% and 18.5%, respectively) (**Figure 2C**). In the wheat grain, phytate is a phosphorus storage molecule that strongly chelates Fe through its six negatively charged phosphate groups and is abundant in bran and aleurone layers of the grain (Brune et al., 1992; Mario Sanz-Penella et al., 2009; Nolan et al., 1987; Schlemmer et al., 2009). The strong chelation of Fe by phytate creates insoluble complexes that resist enzymatic digestion and absorption during animal digestion (Gupta et al., 2013; R. Hurrell & Egli, 2010). Most of the bran and aleurone were removed by grain milling to generate white wheat flour in this study. However, phytate is typically still present in white wheat flour at concentrations of about 2-6 mg/g (Longin et al., 2023). Our XANES analysis detected Fe(III)-phytate as the most dominant Fe species in wheat and soy flours (**Figure 2C**). Following breadmaking, however, Fe(III)-phytate was only detected in the 2% soy flour enriched bread at 14.4% and not in any other bread type. The low proportion of Fe(III)-phytate in bread after baking may be attributed to the enzymatic activity of phytases released during fermentation. Previous studies have shown that yeast fermentation induces phytase enzymatic activity, reducing phytate concentration and releasing Fe to bind with more available ligands such as amino acids including histidine (Nielsen et al., 2013; Nolan et al., 1987; Rodriguez-Ramiro et al., 2017; Suryani et al., 2021). Our XANES detected 72.5-80.5% Fe in bread in the form of Fe(III)-His species and 11.1-15.2% Fe in the form of Fe(III)-DMA species (**Figure 2C**). The imidazole side chain of histidine (a Lewis base), which contains a nitrogen-rich five-membered ring, can donate lone pairs of electrons to metal ions like Fe³ and form stable Fe-histidine complexes via coordinate covalent bonds. It should be noted here that Fe could also be bound by other amino acids having a similar structure, hence we consider these results as representative of Fe(III) bound to histidine or to histidine-like environments. On the other hand DMA, a mugineic acid family phytosiderophore produced by wheat, is a highly effective Fe chelator that plays a central role in Fe solubilization and transport in graminaceous plants (Eagling, Neal, et al., 2014; Kobayashi et al., 2019). Our findings imply that the fermentation or breadmaking process released Fe from phytate complexes and subsequently allowed the chelation of liberated Fe with histidine and DMA.

To our knowledge, there are no published studies that describe Fe(III)–histidine (or histidine-like) species in food and its effect on Fe bioavailability during human digestion. However, several food-based studies show that amino acids, peptides, and protein hydrolysates can chelate Fe and enhance its solubility, retention, and mammalian gut absorption. For example, Caco-2 cell model studies have demonstrated that Fe bioavailability was increased by whey protein hydrolysates (papain and alcalase) which contain histidine (Nogueira et al., 2022; Piskin et al., 2022; Shilpashree et al., 2020). In male albino rats, histidine increased the absorption (blood serum and liver uptake) and tissue retention (small intestine) of radiolabeled Fe ( Fe) using an intestinal loop feeding technique with FeSO_4_ and histidine (Kroe et al., 1963). A human study observed that partially digested peptides from muscle proteins (which likely contain histidine and cysteine residues) enhanced nonheme Fe absorption (R. F. Hurrell et al., 2006). Fe(III)-DMA complexes are known for their solubility and stability under intestinal conditions, which supports their potential to enhance human Fe bioavailability (Bashir et al., 2012a, 2013; Higuchi et al., 2001; Lee et al., 2012b). Prior studies have demonstrated that exogenous application or dietary inclusion of DMA improves Fe uptake in animal systems, including Caco-2 cell assays and *in vivo* models (Bashir et al., 2012b; Beasley, Hart, et al., 2019; Eagling, Wawer, et al., 2014; Lee et al., 2012c; Zheng et al., 2010). The high abundance of Fe(III)–histidine and Fe(III)-DMA compared to Fe(III)-phytate in bread suggests that the Fe in bread is in a more bioavailable form than in flour. Caco-2 cell assays have previously shown that Fe chelated to NA is a strong Fe bioavailability enhancer (Beasley, Hart, et al., 2019; Eagling, Wawer, et al., 2014). In our study, 2% and 5% soy flour enrichment in bread led to 149% and 516% increases in bread NA concentrations, respectively (**Figure 1B**). The increased NA concentration observed in the 2% and 5% soy flour enriched breads can be attributed to the high NA concentrations found in soy flour. Soy flour contains up to 593 nmol/g dry weight NA which is approximately 30-fold higher than wheat flour (Beasley, Bonneau, et al., 2019; Nozoye et al., 2014).

Our XANES did not detect any Fe(II)-NA species in soy flour (**Figure 2**), likely because other ligands with stronger affinities for Fe than NA, such as phytate and histidine, were abundant in the soy flour. Similarly to soy flour, Fe(II)-NA species were not detected in bread, possibly due to the abundance of other Fe chelating species such as histidine and DMA.

### In vitro Fe bioaccessibility was higher in 2% and 5% soy flour enriched breads

We used the INFOGEST 2.0 *in vitro* digestion model to evaluate the fraction of Fe that is released from the bread matrix during digestion, which may become available for intestinal absorption. Interestingly, 2% and 5% soy flour enrichment in bread increased Fe bioaccessibility by up to 31% in the intestinal phase (**Figure 3**) despite no change observed in Fe concentration of breads (**Figure 1C**). The increase in Fe bioaccessibility detected in the intestinal phase is likely due to the activity of INFOGEST 2.0 enzymes, pepsin, pancreatin, and amylase, which were able to more efficiently release Fe from the soy flour enriched bread matrix (proteins, starch, cell walls etc.) into the aqueous soluble phase of the digesta (**Figure 3**). The increase in Fe bioaccessibility in 2% and 5% soy flour enriched breads could be due to altered Fe speciation of the soy flour enriched breads compared to the industry control. However, our XANES analysis did not detect significant differences in the Fe speciation of the soy flour enriched breads compared to the industry control. Therefore, the increased Fe bioaccessibility in the 2% and 5% soy flour enriched breads, compared to the industry control, may be due to other bioaccessible Fe species that were below the detection threshold of XANES, such as NA-chelated Fe or Fe bound to different amino acids (which were not resolved using XANES).

### 2% and 5% soy flour enriched breads increased chicken intestinal villi surface area, altered gut bacterial populations and may have affected Fe related gene expression

Enterocytes are intestinal epithelial cells that regulate the absorption of Fe from digested food in the small intestine into the bloodstream for distribution throughout the body, before being stored in the liver. The concentration of Fe in the liver and expression of enterocyte transporters such as *PAT1* (importer of small organic molecules chelated to Fe) and *DMT1* (ferrous Fe importer) are useful indicators of Fe status in the *Gallus gallus* model (Collins, 2021; Knutson, 2017; Murata et al., 2021). Further, inhibition of ferroportin, an enterocyte Fe exporter, is a well-established mechanism to reduce excess Fe transfer into the bloodstream and prevent systemic Fe toxicity (Andrews, 2008; Collins et al., 2008; Meyron-Holtz et al., 2004). For the soy flour enriched breads, Fe concentrations within the liver of the *Gallus gallus* model and mRNA expression of *PAT1* and *DMT1* in the enterocyte did not change despite higher bioaccessible Fe in the 2% and 5% soy flour enriched white breads (**Figure 5**). The ferroportin expression in the enterocyte of WB administered bread had a decreasing trend in soy flour enriched bread, although this trend was not statistically significant. The lowering ferroportin expression in the enterocytes of WB administration could be due to the sufficient supply of Fe provided by any WB bread administration to the developing eggs. Compared to the water administered developing eggs, the administration of all WB groups (industry control and soy enriched breads) led to significantly lowered mRNA expression of ferroportin. Together these Fe related gene expression changes in the chicken enterocytes indicate a slightly improved Fe status in the WB administered groups compared to the water administered control. To comprehensively understand the effect of soy flour enrichment on ferroportin expression compared to the industry control, future experiments should use a higher number of replicates and a broader examination of Fe transport regulators, including hepcidin, a liver-derived peptide hormone that regulates systemic Fe homeostasis by binding to ferroportin (Collins et al., 2008). Long-term feeding trials with chicken hatchlings under controlled nutritional conditions, particularly when external feed sources are limited and hatchlings do not rely on residual yolk reserves, are likely necessary to reveal the full impact of soy enriched breads.

Interestingly, two vitamin A homeostasis genes had lower mRNA expression in the chicken intestine when the 2% and 5% soy flour enriched breads were administered compared to the 1% soy incorporated bread (**Figure 5**). Cellular retinol binding protein 2 (CRBP2) binds and traffics retinol (the alcohol version of vitamin A) in enterocytes and Lecithin retinol acyltransferase (LRAT) esterifies CRBP2-retinol complexes for storage or export (Ask et al., 2021; Calderon et al., 2022; Silvaroli et al., 2021). The lower expression of *CRBP2* and *LRAT* in the enterocytes of WB administered developing eggs implies that either soy enrichment in bread led to improved retinol status in the *Gallus gallus* model or that phytochemicals from the soy flour perturbed vitamin A signaling without changing retinol status. Soy flour is not known to have high levels of β-carotene, the common precursor of retinol in plants (Gebregziabher et al., 2023; Kim et al., 2012; Rozzell, 2013). Therefore, further investigation into both the retinol concentrations of soy-enriched bread and retinol status of the *Gallus gallus* model is required to determine if soy-enriched bread leads to improved vitamin A absorption in animals.

Soy flour provides a rich source of polyphenols, tannins, and isoflavones that can regulate epithelial cell proliferation and differentiation, thereby promoting mucosal remodeling (Al-Nakkash & Kubinski, 2020; Ma et al., 2022; Mithul Aravind et al., 2021; Xie et al., 2023; Zhao & Jiang, 2021). The 5% soy-enriched bread led to a higher villus surface area in the intestine lining of WB administered developing eggs (**Figure 6**), suggesting that a higher concentration of soy flour encouraged greater epithelial cell differentiation and led to a larger villus surface area. However, further research is required to determine how this may impact intestinal nutrient absorption efficiency. Both the 2% and 5% soy flour enriched breads reduced the abundance of *Bifidobacterium*, *Clostridium*, and *Lactobacillus* plantarum compared to the industry control (**Figure 7**). Studies have shown that *Bifidobacterium* and *Clostridium* can synergistically regulate epithelial cell proliferation and differentiation via the production of short-chain fatty acids (SCFA) (Akhtar et al., 2022; Peng et al., 2023b; van der Hee & Wells, 2021). Whether the villi surface area in the intestine lining of WB5 administered developing eggs increased due to the action of SCFAs produced by intestinal microbial shifts will require further investigation using targeted SCFA supplementation, inhibition of SCFA receptors, or controlled microbiota transplantation in the *Gallus gallus* model.

## Conclusion

Soy flour enrichment represents a practical strategy to increase Fe nutrition in bread as soy flour is already widely used as a textural improver in breadmaking. However, Fe speciation and bioaccessibility in soy flour enriched breads have until now not been reported. In this study we determined that the dominant Fe species in white bread were Fe(III)-histidine and then Fe(III)-DMA. Numerous studies have demonstrated that these Fe species are significantly more bioavailable than the dominant Fe(III)-phytate species that we detected in soy and wheat flour. We also observed that soy flour enrichment of 8% or higher resulted in harder and darker breadcrumbs that are associated with low consumer acceptability. We furthermore used the chicken intra-amniotic administration model to evaluate chicken Fe status and intestinal functionality in response to soy flour-enrichment of white bread. Despite higher Fe bioaccessibility and NA concentrations in 2% and 5% soy flour enriched breads, Fe status did not significantly improve in chicken hatchlings administered with these breads. However, soy enrichment of white bread did lead to significant changes to the chicken intestinal villus surface area, bacterial populations and vitamin A homeostasis markers. Longer-term feeding trials are required to determine the full impact of soy flour enriched breads on chicken (and ultimately human) gut health, nutrient absorption, and to determine if higher bioaccessible Fe in the 2% and 5% breads leads to improved Fe absorption over the long term. Overall, this study has found that 2% and 5% soy flour enrichment of bread can lead to improved Fe nutritional outcomes for consumers while maintaining acceptable quality characteristics.

## Author Contributions

AATJ, ET, JTB, EL, CLD and RP conceptualized the project. AATJ sourced project funding and provided resources for the project. AATJ, JTB and ET provided supervision. LF provided supervision for all bread baking experiments and analysis. RP, AATJ and JTB assisted with bread production. RP performed bread quality experiments. JTB and RP quantified nicotianamine and deoxymugeneic acid. RP and JTB performed *in vitro* digestions. EL and CLD supervised Synchrotron XAS experiment and CD, AATJ, JTB and RP conducted the Synchrotron experiment. EL, CLD and RP analysed the Synchrotron data. CJ performed the intra-amniotic experiment. RP and CJ analysed all intra-amniotic administration experimental data. RP and OCF generated the figures. RP and CJ prepared the original draft. RP, OCF, AATJ, ET and EL provided revisions.

## References

Agrizzi Verediano, T., Agarwal, N., Stampini Duarte Martino, H., Kolba, N., Grancieri, M., Dias Paes, M. C., & Tako, E. (2022). Effect of Black Corn Anthocyanin-Rich Extract (Zea mays L.) on Cecal Microbial Populations In Vivo (Gallus gallus). Nutrients, 14(21), 4679. 10.3390/nu14214679

Agrizzi Verediano, T., Stampini Duarte Martino, H., Kolba, N., Fu, Y., Cristina Dias Paes, M., & Tako, E. (2022). Black corn (Zea mays L.) soluble extract showed anti-inflammatory effects and improved the intestinal barrier integrity in vivo (Gallus gallus). Food Research International, 157. 10.1016/j.foodres.2022.111227

Akhtar, M., Chen, Y., Ma, Z., Zhang, X., Shi, D., Khan, J. A., & Liu, H. (2022). Gut microbiota-derived short chain fatty acids are potential mediators in gut inflammation. In Animal Nutrition (Vol. 8, pp. 350–360). KeAi Communications Co. 10.1016/j.aninu.2021.11.005

Alghamdi, S. S., Khan, M. A., El-Harty, E. H., Ammar, M. H., Farooq, M., & Migdadi, H. M. (2018). Comparative phytochemical profiling of different soybean (Glycine max (L.) Merr) genotypes using GC–MS. Saudi Journal of Biological Sciences, 25(1), 15–21. 10.1016/j.sjbs.2017.10.014

Al-Nakkash, L., & Kubinski, A. (2020). Soy Isoflavones and Gastrointestinal Health. In Current Nutrition Reports (Vol. 9, Number 3, pp. 193–201). Springer. 10.1007/s13668-020-00314-4

Andrews, N. C. (2008). Forging a field: The golden age of iron biology. Blood, 112(2), 219–230. 10.1182/blood-2007-12-077388

Armah, A., Jackson, C., Kolba, N., Gracey, P. R., Shukla, V., Padilla-Zakour, O. I., Warkentin, T., & Tako, E. (2024). Effects of Pea (Pisum sativum) Prebiotics on Intestinal Iron-Related Proteins and Microbial Populations In Vivo (Gallus gallus). Nutrients, 16(12). 10.3390/nu16121856

Asad, M., Wang, Z., Javed, A., Pan, J., Aamir, J., Zhong, J., & Wang, Z. (2026). Bioactivities and Functional Potential of Soy-Derived Small Peptides (2–5 Amino Acids): A Comprehensive Review. Journal of Agricultural and Food Chemistry, 74(36), 28083–28111. 10.1021/acs.jafc.6c07723

Ask, N. M., Leung, M., Radhakrishnan, R., & Lobo, G. P. (2021). Vitamin a transporters in visual function: A mini review on membrane receptors for dietary vitamin a uptake, storage, and transport to the eye. In Nutrients (Vol. 13, Number 11). MDPI. 10.3390/nu13113987

Bashir, K., Ishimaru, Y., & Nishizawa, N. K. (2012a). Molecular mechanisms of zinc uptake and translocation in rice. Plant and Soil, 361(1–2), 189–201. 10.1007/s11104-012-1240-5

Bashir, K., Ishimaru, Y., & Nishizawa, N. K. (2012b). Molecular mechanisms of zinc uptake and translocation in rice. Plant and Soil, 361(1–2), 189–201. 10.1007/s11104-012-1240-5

Bashir, K., Nozoye, T., Ishimaru, Y., Nakanishi, H., & Nishizawa, N. K. (2013). Exploiting new tools for iron bio-fortification of rice. Biotechnology Advances, 31(8), 1624–1633. 10.1016/j.biotechadv.2013.08.012

Beasley, J. T., Bonneau, J. P., Moreno-Moyano, L. T., Callahan, D. L., Howell, K. S., Tako, E., Taylor, J., Glahn, R. P., Appels, R., & Johnson, A. A. T. (2022). Multi-year field evaluation of nicotianamine biofortified bread wheat. Plant Journal, 109(5), 1168–1182. 10.1111/tpj.15623

Beasley, J. T., Bonneau, J. P., Sánchez-Palacios, J. T., Moreno-Moyano, L. T., Callahan, D. L., Tako, E., Glahn, R. P., Lombi, E., & Johnson, A. A. T. (2019). Metabolic engineering of bread wheat improves grain iron concentration and bioavailability. Plant Biotechnology Journal, 17(8), 1514– 1526. 10.1111/pbi.13074

Beasley, J. T., Hart, J. J., Tako, E., Glahn, R. P., & Johnson, A. A. T. (2019). Investigation of Nicotianamine and 2? Deoxymugineic Acid as Enhancers of Iron Bioavailability in Caco-2 Cells. Nutrients, 11.

Brodkorb, A., Egger, L., Alminger, M., Alvito, P., Assunção, R., Ballance, S., Bohn, T., Bourlieu-Lacanal, C., Boutrou, R., Carrière, F., Clemente, A., Corredig, M., Dupont, D., Dufour, C., Edwards, C., Golding, M., Karakaya, S., Kirkhus, B., Le Feunteun, S., … Recio, I. (2019). INFOGEST static in vitro simulation of gastrointestinal food digestion. Nature Protocols, 14(4), 991–1014. 10.1038/s41596-018-0119-1

Brune, M., Rossander-Hãoeltã‰n, L., Hallberg, L., Gleerãoepand, A., & Sandberg, A.-S. (1992). Human and Clinical Nutrition Iron Absorption from Bread in Humans: Inhibiting Effects of Cereal Fiber, Phytate and Inositol Phosphates with Different Numbers of Phosphate Groups1.

Cabello-Olmo, M., Krishnan, P. G., Araña, M., Oneca, M., Díaz, J. V., Barajas, M., & Rovai, M. (2023). Development, Analysis, and Sensory Evaluation of Improved Bread Fortified with a Plant-Based Fermented Food Product. Foods, 12(15). 10.3390/foods12152817

Calderon, R. M., Smith, C. A., Miedzybrodzka, E. L., Silvaroli, J. A., Golczak, M., Gribble, F. M., Reimann, F., & Blaner, W. S. (2022). Intestinal Enteroendocrine Cell Signaling: Retinol-binding Protein 2 and Retinoid Actions. Endocrinology (United States), 163(7). 10.1210/endocr/bqac064

Cheng, J., Kolba, N., Sisser, P., Turjeman, S., Even, C., Koren, O., & Tako, E. (2022). Intraamniotic Administration (Gallus gallus) of Genistein Alters Mineral Transport, Intestinal Morphology, and Gut Microbiota. Nutrients, 14(17). 10.3390/nu14173473

Collins, J. F. (2021). Iron chelates hitch a ride on PAT1. In Journal of Biological Chemistry (Vol. 296). American Society for Biochemistry and Molecular Biology Inc. 10.1016/j.jbc.2021.100418

Collins, J. F., Wessling-Resnick, M., & Knutson, M. D. (2008). Hepcidin regulation of iron transport. Journal of Nutrition, 138(11), 2284–2288. 10.3945/jn.108.096347

Crosta, L., Melillo, A., & Schnitzer, P. (2016). Avian Medicine, Chapter 15 -Reproduction (Vol. 3). 10.1016/B978-0-7234-3832-8.00015-8

De Brier, N., Gomand, S. V., Donner, E., Paterson, D., Smolders, E., Delcour, J. A., & Lombi, E. (2016). Element distribution and iron speciation in mature wheat grains (Triticum aestivum L.) using synchrotron X-ray fluorescence microscopy mapping and X-ray absorption near-edge structure (XANES) imaging. Plant Cell and Environment, 39(8), 1835–1847. 10.1111/pce.12749

Doxastakis, G., Zafiriadis, I., Irakli, M., Marlani, H., & Tananaki, C. (2002). Lupin, soya and triticale addition to wheat flour doughs and their effect on rheological properties. Food Chemistry, 77(2), 219–227. 10.1016/S0308-8146(01)00362-4

Eagling, T., Neal, A. L., McGrath, S. P., Fairweather-Tait, S., Shewry, P. R., & Zhao, F. J. (2014). Distribution and speciation of iron and zinc in grain of two wheat genotypes. Journal of Agricultural and Food Chemistry, 62(3), 708–716. 10.1021/jf403331p

Eagling, T., Wawer, A. A., Shewry, P. R., Zhao, F. J., & Fairweather-Tait, S. J. (2014). Iron bioavailability in two commercial cultivars of wheat: Comparison between wholegrain and white flour and the effects of nicotianamine and 2′-deoxymugineic acid on iron uptake into Caco-2 cells. Journal of Agricultural and Food Chemistry, 62(42), 10320–10325. 10.1021/jf5026295

Faber, M., Kvalsvig, J. D., Lombard, C. J., & Spinnler Benadé, A. J. (2005). Effect of a fortified maize-meal porridge on anemia, micronutrient status, and motor development of infants 1–3.

Field, M. S., Mithra, P., & Peña-Rosas, J. P. (2021). Wheat flour fortification with iron and other micronutrients for reducing anaemia and improving iron status in populations. In Cochrane Database of Systematic Reviews (Vol. 2021, Number 1). John Wiley and Sons Ltd. 10.1002/14651858.CD011302.pub3

Food fortification Initiative. (2024). NAVIGATING CHANGE, MAXIMIZING IMPACT 2024 Annual Report.

Gebregziabher, B. S., Zhang, S. rui, Azam, M., Qi, J., Agyenim-Boateng, K. G., Feng, Y., Liu, Y. tian, Li, J., Li, B., & Sun, J. ming. (2023). Natural variations and geographical distributions of seed carotenoids and chlorophylls in 1 167 Chinese soybean accessions. Journal of Integrative Agriculture, 22(9), 2632–2647. 10.1016/j.jia.2022.10.011

Gupta, R. K., Gangoliya, S. S., & Singh, N. K. (2013). Reduction of phytic acid and enhancement of bioavailable micronutrients in food grains. Journal of Food Science and Technology, 52(2), 676–684. 10.1007/s13197-013-0978-y

Ha, K., Mani, V., Park, S., Kim, S., Lee, S., Kim, J. K., Lee, J. S., Lee, J. Y., Park, S. K., Park, H. R., Kim, J. A., & Shin, K. S. (2025). Dynamic polyphenolic profiling of soybean seeds and leaves during developmental stages. Scientific Reports, 15(1). 10.1038/s41598-025-23063-2

Han, F., Sun, Y., Song, J., Zhang, X., Yan, C., Wang, Y., Chen, S., Ma, C., & Li, H. (2025). Ultrasound-assisted fermentation of doughs enriched with 7S and 11S soy protein fractions: impacts on quality and protein–protein interactions. Food Research International, 221, 117619. 10.1016/j.foodres.2025.117619

Helmyati, S., Lusmilasari, L., Sandhi, A., Hardiyanti, M., Rosilia, G., Rachmawati, Y. N., & Aristyarini, M. (2025). Systematic review on supplementation, fortification, and food-based interventions for preventing iron deficiency anemia in low- and middle-income countries. Asia Pacific Journal of Clinical Nutrition, 34(1), 10–35. 10.6133/apjcn.202502_34(1).0002

Helou, C., Jacolot, P., Niquet-Léridon, C., Gadonna-Widehem, P., & Tessier, F. J. (2016). Maillard reaction products in bread: A novel semi-quantitative method for evaluating melanoidins in bread. Food Chemistry, 190, 904–911. 10.1016/j.foodchem.2015.06.032

Higuchi, K., Watanabe, S., Takahashi, M., Kawasaki, S., Nakanishi, H., Nishizawa, N. K., & Mori, S. (2001). Nicotianamine synthase gene expression differs in barley and rice under Fe-deficient conditions. The Plant Journal, 25(2), 159–167. 10.1111/j.1365-313x.2001.00951.x

Hodge, J. E. (1953). Chemistry of Browning Reactions in Model Systems. Journal of Agricultural and Food Chemistry. https://pubs.acs.org/sharingguidelines

Hurrell, R. (2002). How to Ensure Adequate Iron Absorption from Iron-fortified Food. ETH Zurich, 7– 15. 10.3929/ethz-b-000422926

Hurrell, R., & Egli, I. (2010). Iron bioavailability and dietary reference values. American Journal of Clinical Nutrition, 91(5), 1461–1467. 10.3945/ajcn.2010.28674F

Hurrell, R. F., Reddy, M. B., Juillerat, M., & Cook, J. D. (2006). The Journal of Nutrition Nutrient Physiology, Metabolism, and Nutrient-Nutrient Interactions Meat Protein Fractions Enhance Nonheme Iron Absorption in Humans 1. In J. Nutr (Vol. 136).

Jackson, C., Kolba, N., & Tako, E. (2023). Assessing the Interactions between Zinc and Vitamin A on Intestinal Functionality, Morphology, and the Microbiome In Vivo (Gallus gallus). Nutrients, 15(12). 10.3390/nu15122754

Jackson, C., Shukla, V., Kolba, N., Agarwal, N., Padilla-Zakour, O. I., & Tako, E. (2022). Empire Apple (Malus domestica) Juice, Pomace, and Pulp Modulate Intestinal Functionality, Morphology, and Bacterial Populations In Vivo (Gallus gallus). Nutrients, 14(23). 10.3390/nu14234955

Karkle, E. N. L., & Beleia, A. (2009). Effect of soaking and cooking on phytate concentration, minerals, and texture of food-type soybeans. Food Science and Technology, 30, 1056–1060. http://www.redalyc.org/articulo.oa?id=395940102034

Kim, M. J., Kim, J. K., Kim, H. J., Pak, J. H., Lee, J. H., Kim, D. H., Choi, H. K., Jung, H. W., Lee, J. D., Chung, Y. S., & Ha, S. H. (2012). Genetic Modification of the Soybean to Enhance the β-Carotene Content through Seed-Specific Expression. PLoS ONE, 7(10). 10.1371/journal.pone.0048287

Knutson, M. D. (2017). Iron transport proteins: Gateways of cellular and systemic iron homeostasis. In Journal of Biological Chemistry (Vol. 292, Number 31, pp. 12735–12743). American Society for Biochemistry and Molecular Biology Inc. 10.1074/jbc.R117.786632

Kobayashi, T., Nozoye, T., & Nishizawa, N. K. (2019). Iron transport and its regulation in plants. Free Radical Biology and Medicine, 133(July 2018), 11–20. 10.1016/j.freeradbiomed.2018.10.439

Kortman, G. A. M., Raffatellu, M., Swinkels, D. W., & Tjalsma, H. (2014). Nutritional iron turned inside out: Intestinal stress from a gut microbial perspective. In FEMS Microbiology Reviews (Vol. 38, Number 6, pp. 1202–1234). Oxford University Press. 10.1111/1574-6976.12086

Kroe, D., Kinney, T. D., Kaufman, N., & Klavins, J. V. (1963). The Influence of Amino Acids on Iron Absorption.

Lee, S., Kim, Y. S., Jeon, U. S., Kim, Y. K., Schjoerring, J. K., & An, G. (2012a). Activation of rice nicotianamine synthase 2 (OsNAS2) enhances iron availability for biofortification. Molecules and Cells, 33(3), 269–275. 10.1007/s10059-012-2231-3

Lee, S., Kim, Y. S., Jeon, U. S., Kim, Y. K., Schjoerring, J. K., & An, G. (2012b). Activation of rice nicotianamine synthase 2 (OsNAS2) enhances iron availability for biofortification. Molecules and Cells, 33(3), 269–275. 10.1007/s10059-012-2231-3

Lee, S., Kim, Y. S., Jeon, U. S., Kim, Y. K., Schjoerring, J. K., & An, G. (2012c). Activation of rice nicotianamine synthase 2 (OsNAS2) enhances iron availability for biofortification. Molecules and Cells, 33(3), 269–275. 10.1007/s10059-012-2231-3

Lee, S., Son, Y., Hwang, J., Kim, M. S., McLaughlin, S. A., Vilchis-Tella, V., Zoeckler, L., Perumal, N., Zyoud, S. H., Zoghi, G., Zia, H., Zhumagaliuly, A., Zhong, C. C., Zhang, L., Zhang, H., Zeru, N. G., Zeariya, M. G. M., Zare, I., Zamora, N., … Kassebaum, N. J. (2025). Global, regional and national burden of dietary iron deficiency from 1990 to 2021: a Global Burden of Disease study. Nature Medicine. 10.1038/s41591-025-03624-8

Lim, J., & Lawless, H. T. (2006). Detection thresholds and taste qualities of iron salts. Food Quality and Preference, 17(6), 513–521. 10.1016/j.foodqual.2005.06.006

Longin, C. F. H., Afzal, M., Pfannstiel, J., Bertsche, U., Melzer, T., Ruf, A., Heger, C., Pfaff, T., Schollenberger, M., & Rodehutscord, M. (2023). Mineral and Phytic Acid Content as Well as Phytase Activity in Flours and Breads Made from Different Wheat Species. International Journal of Molecular Sciences, 24(3). 10.3390/ijms24032770

Loveikyte, R., Bourgonje, A. R., van Goor, H., Dijkstra, G., & van der Meulen – de Jong, A. E. (2023). The effect of iron therapy on oxidative stress and intestinal microbiota in inflammatory bowel diseases: A review on the conundrum. In Redox Biology (Vol. 68). Elsevier B.V. 10.1016/j.redox.2023.102950

Lv, Y., Liu, Q., Bao, X., Tang, W., Yang, B., & Guo, S. (2009). Identification and Characteristics of Iron-Chelating Peptides from Soybean Protein Hydrolysates Using IMAC-Fe3+. Journal of Agricultural and Food Chemistry, 57(11), 4593–4597. 10.1021/JF9000204

Ma, X., Cui, Y., Tian, Z., & Yu, M. (2022). Effect of Soybean Isoflavones on Proliferation and Related Gene Expression of Sow Mammary Gland Cells In Vitro. Animals, 12(23). 10.3390/ani12233241

Malesza, I. J., Bartkowiak-Wieczorek, J., Winkler-Galicki, J., Nowicka, A., Dzięciołowska, D., Błaszczyk, M., Gajniak, P., Słowińska, K., Niepolski, L., Walkowiak, J., & Mądry, E. (2022). The Dark Side of Iron: The Relationship between Iron, Inflammation and Gut Microbiota in Selected Diseases Associated with Iron Deficiency Anaemia—A Narrative Review. In Nutrients (Vol. 14, Number 17). MDPI. 10.3390/nu14173478

Mario Sanz-Penella, J., Tamayo-Ramos, J. A., Sanz, Y., & Haros, M. (2009). Phytate Reduction in Bran-Enriched Bread by Phytase-Producing Bifidobacteria. J. Agric. Food Chem, 57, 10239–10244. 10.1021/jf9023678

Martino, H. S. D., Kolba, N., & Tako, E. (2020a). Yacon (Smallanthus sonchifolius) flour soluble extract improve intestinal bacterial populations, brush border membrane functionality and morphology in vivo (Gallus gallus). Food Research International, 137. 10.1016/j.foodres.2020.109705

Martino, H. S. D., Kolba, N., & Tako, E. (2020b). Yacon (Smallanthus sonchifolius) flour soluble extract improve intestinal bacterial populations, brush border membrane functionality and morphology in vivo (Gallus gallus). Food Research International, 137. 10.1016/j.foodres.2020.109705

Martorell, R., Ascencio, M., Tacsan, L., Alfaro, T., Young, M. F., Addo, O. Y., Dary, O., & Flores-Ayala, R. (2015). Effectiveness evaluation of the food fortification program of Costa Rica: Impact on anemia prevalence and hemoglobin concentrations in women and children. American Journal of Clinical Nutrition, 101(1), 210–217. 10.3945/ajcn.114.097709

Meyron-Holtz, E. G., Ghosh, M. C., & Rouault, T. A. (2004). Mammalian tissue oxygen levels modulate iron-regulatory protein activities in vivo. Science, 306(5704), 2087–2090. 10.1126/science.1103786

Minekus, M., Alminger, M., Alvito, P., Ballance, S., Bohn, T., Bourlieu, C., Carrière, F., Boutrou, R., Corredig, M., Dupont, D., Dufour, C., Egger, L., Golding, M., Karakaya, S., Kirkhus, B., Le Feunteun, S., Lesmes, U., MacIerzanka, A., MacKie, A., … Brodkorb, A. (2014). A standardised static in vitro digestion method suitable for food-an international consensus. Food and Function, 5(6), 1113–1124. 10.1039/c3fo60702j

Mithul Aravind, S., Wichienchot, S., Tsao, R., Ramakrishnan, S., & Chakkaravarthi, S. (2021). Role of dietary polyphenols on gut microbiota, their metabolites and health benefits. In Food Research International (Vol. 142). Elsevier Ltd. 10.1016/j.foodres.2021.110189

Moradi, M., Bolandi, M., Arabameri, M., Karimi, M., Baghaei, H., Nahidi, F., & Eslami Kanafi, M. (2021). Semi-volume gluten-free bread: effect of guar gum, sodium caseinate and transglutaminase enzyme on the quality parameters. Journal of Food Measurement and Characterization, 15(3), 2344–2351. 10.1007/s11694-021-00823-y

Murata, Y., Yoshida, M., Sakamoto, N., Morimoto, S., Watanabe, T., & Namba, K. (2021). Iron uptake mediated by the plant-derived chelator nicotianamine in the small intestine. Journal of Biological Chemistry, 296(20), 100195. 10.1074/JBC.RA120.015861

Njoroge, J. N., Ouma, J. P., & Okwiri Ojwang, P. P. (2026). Multi-environment stability of soybean for seed phytic acid and yield. Journal of Crop Improvement, 40(1), 71–94. 10.1080/15427528.2026.2615011

Nolan, K. B., Duffin, P. A., & Mcweeny, D. J. (1987). Effects of Phytate on Mineral Bioavailability. In Vitro Studies on Mg2+, Ca2+, Fe3+, Cu2+ and Zn2+ (also Cd2+) Solubilities in the Presence of Phytate. In J. Sci. Food Agric (Vol. 40).

Nozoye, T., Kim, S., Kakei, Y., Takahashi, M., Nakanishi, H., & Nishizawa, N. K. (2014). Enhanced levels of nicotianamine promote iron accumulation and tolerance to calcareous soil in soybean. Bioscience, Biotechnology and Biochemistry, 78(10), 1677–1684. 10.1080/09168451.2014.936350

Otegbayo, *, Adebiyi, B. O., Bolaji, O. M., & Olunlade, O. A. (2018). Effect of soy enrichment on bread quality. In International Food Research Journal (Vol. 25, Number 3).

Pachón, H., Spohrer, R., Mei, Z., & Serdula, M. K. (2015). Evidence of the effectiveness of flour fortification programs on iron status and anemia: A systematic review. Nutrition Reviews, 73(11), 780–795. 10.1093/nutrit/nuv037

Peng, Y., Zhao, D., Li, M., Wen, X., & Ni, Y. (2023a). The Interactions of Soy Protein and Wheat Gluten for the Development of Meat-like Fibrous Structure. In Molecules (Vol. 28, Number 21). Multidisciplinary Digital Publishing Institute (MDPI). 10.3390/molecules28217431

Peng, Y., Zhao, D., Li, M., Wen, X., & Ni, Y. (2023b). The Interactions of Soy Protein and Wheat Gluten for the Development of Meat-like Fibrous Structure. In Molecules (Vol. 28, Number 21). Multidisciplinary Digital Publishing Institute (MDPI). 10.3390/molecules28217431

Pongrac, P., Arčon, I., Castillo-Michel, H., & Vogel-Mikuš, K. (2020a). Mineral element composition in grain of awned and awnletted wheat (Triticum aestivum l.) cultivars: Tissue-specific iron speciation and phytate and non-phytate ligand ratio. Plants, 9(1). 10.3390/plants9010079

Pongrac, P., Arčon, I., Castillo-Michel, H., & Vogel-Mikuš, K. (2020b). Mineral element composition in grain of awned and awnletted wheat (Triticum aestivum l.) cultivars: Tissue-specific iron speciation and phytate and non-phytate ligand ratio. Plants, 9(1). 10.3390/plants9010079

Purlis, E. (2010). Browning development in bakery products -A review. In Journal of Food Engineering (Vol. 99, Number 3, pp. 239–249). 10.1016/j.jfoodeng.2010.03.008

Redd, A. J., Pike, O. A., & Ahlborn, G. J. (2024). Effects of microbial transglutaminase on gluten-free sourdough bread structure and loaf characteristics. Journal of Cereal Science, 115. 10.1016/j.jcs.2023.103833

Ribotta, P. D., Pérez, G. T., Añón, M. C., & León, A. E. (2010). Optimization of additive combination for improved soy-wheat bread quality. Food and Bioprocess Technology, 3(3), 395–405. 10.1007/s11947-008-0080-z

Rozzell, D. (2013). Determination of Beta-Carotene in Soybean Seed by HPLC with C30 Bonded-Phase Column. www.eplbas.com

Schlemmer, U., Frølich, W., Prieto, R. M., & Grases, F. (2009). Phytate in foods and significance for humans: Food sources, intake, processing, bioavailability, protective role and analysis. In Molecular Nutrition and Food Research (Vol. 53, Number SUPPL. 2, pp. S330–S375). Wiley-VCH Verlag. 10.1002/mnfr.200900099

Sciarini, L. S., Pérez, G. T., de Lamballerie, M., León, A. E., & Ribotta, P. D. (2012). Partial-Baking Process on Gluten-Free Bread: Impact of Hydrocolloid Addition. Food and Bioprocess Technology, 5(5), 1724–1732. 10.1007/s11947-011-0529-3

Silvaroli, J. A., Plau, J., Adams, C. H., Banerjee, S., Widjaja-Adhi, M. A. K., Blaner, W. S., & Golczak, M. (2021). Molecular basis for the interaction of cellular retinol binding protein 2 (CRBP2) with nonretinoid ligands. Journal of Lipid Research, 62. 10.1016/J.JLR.2021.100054

Taghdir, M., Mazloomi, S. M., Honar, N., Sepandi, M., Ashourpour, M., & Salehi, M. (2017). Effect of soy flour on nutritional, physicochemical, and sensory characteristics of gluten-free bread. Food Science and Nutrition, 5(3), 439–445. 10.1002/fsn3.411

Tako, E., Ferket, P. R., & Uni, Z. (2005). Changes in chicken intestinal zinc exporter mRNA expression and small intestinal functionality following intra-amniotic zinc-methionine administration. Journal of Nutritional Biochemistry, 16(6), 339–346. 10.1016/j.jnutbio.2005.01.002

Traynham, T. L., Myers, D. J., Carriquiry, A. L., & Johnson, L. A. (2007). Evaluation of water-holding capacity for wheat-soy flour blends. JAOCS, Journal of the American Oil Chemists’ Society, 84(2), 151–155. 10.1007/s11746-006-1018-0

van der Hee, B., & Wells, J. M. (2021). Microbial Regulation of Host Physiology by Short-chain Fatty Acids. In Trends in Microbiology (Vol. 29, Number 8, pp. 700–712). Elsevier Ltd. 10.1016/j.tim.2021.02.001

Wang, M., Gao, H., Wang, J., Cao, C., Ying, X., Wei, Y., Yu, Z., Shao, J., Dong, H., & Yang, M. (2022). Global burden and inequality of iron deficiency: findings from the Global Burden of Disease datasets 1990–2017. Nutrition Journal, 21(1), 1–10. 10.1186/s12937-022-00771-3

Wang, X., Kolba, N., Liang, J., & Tako, E. (2019). Aleterations in gut microflora populations and brush border functionality following intra-amniotic administration (Gallus gallus) of wheat bran prebiotic extracts. Food & Function, 10, 4834–4843. 10.1039/c9fo00836e

Wang, X., Yang, R., Jin, X., Zhou, Y., Han, Y., & Gu, Z. (2015). Distribution of phytic acid and associated catabolic enzymes in soybean sprouts and indoleacetic acid promotion of Zn, Fe, and Ca bioavailability. Food Science and Biotechnology, 24(6), 2161–2167. 10.1007/s10068-015-0288-4

Xie, F., Yang, W., Xing, M., Zhang, H., & Ai, L. (2023). Natural polyphenols-gut microbiota interactions and effects on glycolipid metabolism via polyphenols-gut-brain axis: A state-of-the-art review. In Trends in Food Science and Technology (Vol. 140). Elsevier Ltd. 10.1016/j.tifs.2023.104171

Yang, Y., Zhang, C., Ma, C. M., Hu, L. S., Bian, X., Wang, B., & Zhang, N. (2024). Impact of soybean protein isolate on gluten-free bread: a comprehensive study of physicochemical properties of gluten-free dough and bread matrix properties. International Journal of Food Science and Technology, 59(1), 251–264. 10.1111/ijfs.16799

Zhang, Y., Guo, X., Shi, C., & Ren, C. (2020a). Effect of soy proteins on characteristics of dough and gluten. Food Chemistry, 318. 10.1016/j.foodchem.2020.126494

Zhang, Y., Guo, X., Shi, C., & Ren, C. (2020b). Effect of soy proteins on characteristics of dough and gluten. Food Chemistry, 318. 10.1016/j.foodchem.2020.126494

Zhao, Y., & Jiang, Q. (2021). Roles of the Polyphenol-Gut Microbiota Interaction in Alleviating Colitis and Preventing Colitis-Associated Colorectal Cancer. In Advances in Nutrition (Vol. 12, Number 2, pp. 546–565). Oxford University Press. 10.1093/advances/nmaa104

Zheng, L., Cheng, Z., Ai, C., Jiang, X., Bei, X., Zheng, Y., Glahn, R. P., Welch, R. M., Miller, D. D., Lei, X. G., & Shou, H. (2010). Nicotianamine, a novel enhancer of rice iron bioavailability to humans. PLoS ONE, 5(4), 1–7. 10.1371/journal.pone.0010190

Zhu, X. Y., Zhong, T., Pandya, Y., & Joerger, R. D. (2002). 16S rRNA-based analysis of microbiota from the cecum of broiler chickens. Applied and Environmental Microbiology, 68(1), 124–137. 10.1128/AEM.68.1.124-137.2002

