## Supplementary tables for "Iron speciation and bioaccessibility of soy flour enriched white bread: insights from synchrotron XAS, INFOGEST 2.0 digestion and the *Gallus gallus* intra-amniotic model"

**Supplementary Table S1.** Composition of bread recipe with varying percentage of soy flour incorporation used in this study.

| **Bread sample** | **Amount used per loaf (~1658g)** | | **% soy flour incorporation** |
| --- | --- | --- | --- |
|  | **White flour (g)** | **Total soy flour (g)** |  |
| WB1 | 1000 | 10 | 1% |
| WB2 | 990 | 20 | 2% |
| WB4 | 970 | 40 | 4% |
| WB5 | 960 | 50 | 5% |
| WB8 | 930 | 80 | 8% |
| WB12 | 890 | 120 | 12% |

**Supplementary Table S2**. Static *in vitro* digestion steps for three digestion phases (INFOGEST 2.0) with supplementary amylase. Lyophilized bread samples (5 g) were digested sequentially at 37 °C. Volumes are given per 5 g of sample and scale linearly with sample mass. Final concentrations are expressed per mL of the phase mixture; enzyme units (U) are defined in the notes to Table 3. SSF, SGF and SIF, simulated salivary, gastric and intestinal fluids (composition in Table S4). CaCl₂·2H₂O (0.3 mol L⁻¹) was added fresh to each phase, immediately before use, to avoid precipitation of calcium salts.

| **Phase** | **Component** | **Stock concentration** | **Volume per 5 g sample** | | **Final concentration in phase mixture** |
| --- | --- | --- | --- | --- | --- |
| Oral  (pH 7.0, 2 min) | Food sample | – | 5 g | | 0.5 g mL⁻¹ |
|  | Simulated salivary fluid (SSF) electrolyte stock | 1.25× *(see Table S4)* | 4.00 mL | | See Table 3 |
|  | α-Amylase (Sigma A6255, porcine pancreas, 1180 U mg⁻¹ protein) | 1500 U mL⁻¹ in distilled water | 0.50 mL | | 75 U mL⁻¹ |
|  | CaCl₂·2H₂O | 0.3 mol L⁻¹ | 25 µL | | 0.75 mmol L⁻¹ |
|  | Distilled water | – | 475 µL | | – |
|  | **Final oral volume** |  | **10.00 mL** | |  |
| Gastric  (pH 3.0, 120 min) | Oral bolus | – | 10.00 mL | | 50% (v/v) |
|  | Simulated gastric fluid (SGF) electrolyte stock | 1.25× *(see Table S4)* | 8.00 mL | | *(see Table S4)* |
|  | Pepsin (Sigma P7012, porcine gastric mucosa, 3200 U mg⁻¹ protein) | 25 000 U mL⁻¹ in distilled water | 1.60 mL | | 2000 U mL⁻¹ |
|  | CaCl₂·2H₂O | 0.3 mol L⁻¹ | 5 µL | | 0.075 mmol L⁻¹ |
|  | HCl (pH adjustment) | 1 mol L⁻¹ | to pH 3.0 | | – |
|  | Distilled water | – | 395 µL | | – |
|  | **Final gastric volume** |  | **20.00 mL** | |  |
| Intestinal  (pH 7.0, 120 min) | Gastric chyme | – | 20.00 mL | | 50% (v/v) |
|  | Simulated intestinal fluid (SIF) electrolyte stock | 1.25× *(see Table S4)* | 11.00 mL | | *(see Table S4)* |
|  | Pancreatin (porcine pancreas) | 800 U mL⁻¹ trypsin activity in SIF (32 mg mL⁻¹) | 5.00 mL | | 100 U mL⁻¹ trypsin activity (intrinsic amylase: 100 U mL⁻¹) |
|  | Bovine bile (Sigma B3883) | 160 mmol L⁻¹ in distilled water | 2.50 mL | 10 mmol L⁻¹ | |
|  | CaCl₂·2H₂O | 0.3 mol L⁻¹ | 40 µL | 0.3 mmol L⁻¹ | |
|  | **Supplementary α-amylase** (Sigma A6255) | 8000 U mL⁻¹ in distilled water | 0.50 mL | +100 U mL⁻¹ (total amylase 200 U mL⁻¹) | |
|  | NaOH (pH adjustment) | 1 mol L⁻¹ | to pH 7.0 | – | |
|  | Distilled water | – | to final volume | – | |
|  | **Final intestinal volume** |  | **40.00 mL** |  | |

**Supplementary Table S3.** Preparation of enzyme, bile and calcium stock solutions used in S2. Quantities correspond to the batch sizes calculated in the master sheet (nine tubes plus spares) and scale proportionally for other batches. Product sources (supplier and catalogue number, where available) and specific activities are given for each reagent; enzyme activities are those stated on the supplier’s vial (α-amylase, pepsin) or in the laboratory stock specification (pancreatin).

| **Reagent** | **Source and specific activity** | **Preparation** | **Working stock concentration** |
| --- | --- | --- | --- |
| **α-Amylase** | Sigma A6255 (porcine pancreas); 1180 U mg⁻¹ protein; 100 mg protein per vial | Primary stock: 100 mg protein (118 000 U) in 4.63 mL distilled water = 25 486 U mL⁻¹.  Working stock: 241.3 µL primary stock + 3858.7 µL distilled water (4.10 mL batch); i.e. 58.9 µL primary stock per mL | 1500 U mL⁻¹ |
| **α-Amylase, supplementary (intestinal phase)** | Sigma A6255 (porcine pancreas); 1180 U mg⁻¹ protein; 100 mg protein per vial | 565.0 µL primary stock (25 486 U mL⁻¹) + 1235.0 µL distilled water (1.80 mL batch); i.e. 313.9 µL primary stock per mL | 8000 U mL⁻¹ |
| **Pepsin** | Sigma P7012 (porcine gastric mucosa); 3200 U mg⁻¹ protein | 62.5 mg pepsin dissolved in 8.0 mL distilled water (7.81 mg mL⁻¹) | 25 000 U mL⁻¹ |
| **Pancreatin** | Porcine pancreas (laboratory stock); amylase 25 U mg⁻¹, lipase 2 U mg⁻¹, trypsin 25 U mg⁻¹ | 0.448 g pancreatin dissolved in 14.0 mL 1.25× SIF (32 mg mL⁻¹) | 800 U mL⁻¹ trypsin activity (800 U mL⁻¹ amylase; 64 U mL⁻¹ lipase) |
| **Bovine bile** | Sigma B3883 (bovine bile extract); M = 603.71 g mol⁻¹ used for calculation | 0.6762 g in 7.0 mL distilled water (96.6 mg mL⁻¹) | 160 mmol L⁻¹ |
| **CaCl₂·2H₂O** | M = 147.01 g mol⁻¹ | 44.1 g L⁻¹ in distilled water | 0.3 mol L⁻¹ |

**Supplementary Table S4.** Electrolyte composition of the simulated digestive fluids. Composition of the 1.25× simulated salivary (SSF), gastric (SGF) and intestinal (SIF) fluids according to INFOGEST 2.0 (Brodkorb et al. 2019, Nature Protocols). Stock solution volumes are for 400 mL of 1.25× fluid made up with distilled water; concentrations are given for the 1.25× stock fluid and for the 1× fluid reached after dilution in the digestion mixtures (1.25× / 1×). CaCl₂·2H₂O is not part of the stored fluids and is listed for reference only (final concentrations in the digestion mixtures: 0.75, 0.075 and 0.3 mmol L⁻¹ for oral, gastric and intestinal phases).

| **Stock solution** | **Stock concentration** | **SSF: mL per 400 mL** | **SSF concentration: 1× (mmol L⁻¹)** | **SGF: mL per 400 mL** | **SGF concentration: 1× (mmol L⁻¹)** | **SIF: mL per 400 mL** | **SIF concentration: 1× (mmol L⁻¹)** |
| --- | --- | --- | --- | --- | --- | --- | --- |
| **KCl** | 0.5 mol L⁻¹ (37.3 g L⁻¹) | 15.1 | 15.1 | 6.9 | 6.9 | 6.8 | 6.8 |
| **KH₂PO₄** | 0.5 mol L⁻¹ (68 g L⁻¹) | 3.7 | 3.7 | 0.9 | 0.9 | 0.8 | 0.8 |
| **NaHCO₃** | 1 mol L⁻¹ (84 g L⁻¹) | 6.8 | 13.6 | 12.5 | 25 | 42.5 | 85 |
| **NaCl** | 2 mol L⁻¹ (117 g L⁻¹) | – | – | 11.8 | 47.2 | 9.6 | 38.4 |
| **MgCl₂·6H₂O** | 0.15 mol L⁻¹ (30.5 g L⁻¹) | 0.5 | 0.15 | 0.4 | 0.12 | 1.1 | 0.33 |
| **(NH₄)₂CO₃** | 0.5 mol L⁻¹ (48 g L⁻¹) | 0.06 | 0.06 | 0.5 | 0.5 | – | – |
| **HCl** | 6 mol L⁻¹ | 0.09 | 1.1 | 1.3 | 15.6 | 0.7 | 8.4 |
| **CaCl₂·2H₂O** (added at use; 1× fluid values, final in digest 0.75 / 0.075 / 0.3) | 0.3 mol L⁻¹ (44.1 g L⁻¹) | – | 1.5 | – | 0.15 | – | 0.6 |

**Supplementary Table S5.** DNA primer sequences used in this study.  *DMT1* (*divalent metal transporter* *1*); *PAT1* (*proton-coupled amino acid transporter 1*); *ZNT1* (*zinc transporter 1*); *CRBP2* (*cellular retinol binding protein 2*); *LRAT* (*lecithin retinol acyltransferase*); *MUC2* (*Mucin 2*); *18S rRNA* (*18S ribosomal RNA*).

| **Analyte** | **Forward Primer (5′-3′)** | **Reverse Primer (5′-3′)** | **Amplicon size (bp)** | **GI/Accession** |
| --- | --- | --- | --- | --- |
| Iron | | | | |
| *DMT1* | TTGATTCAGAGCCTCCCATTAG | GCGAGGAGTAGGCTTGTATTT | 101 | 206597489 |
| *Ferroportin* | CTCAGCAATCACTGGCATCA | ACTGGGCAACTCCAGAAATAAG | 98 | 61098365 |
| *PAT1* | CCTCCATTGGGTACTTCTTACTG | CAGCACTGGGCACAGATATT | 135 | CR524358.1 |
| Zinc | | | | |
| *ZNT1* | GGTAACAGAGCTGCCTTAACT | GGTAACAGAGCTGCCTTAACT | 105 | 54109718 |
| *Δ6 desaturase* | GGCGAAAGTCAGCCTATTGA | AGGTGGGAAGATGAGGAAGA | 93 | 261865208 |
| Brush Border Membrane Functionality | | | | |
| *CRBP2* | GGCTACATGGTTGCACTAGACA | AACCACCCGGTTATCGAGTC | 195 | NM_001277417.1 |
| *LRAT* | GATTTTGCCTATGGCGGCAG | TTGTCGGTCTGGAAGCTGAC | 197 | XM_420371.7 |
| *MUC2* | CCTGCTGCAAGGAAGTAGAA | GGAAGATCAGAGTGGTGCATAG | 272 | 423101 |
| Housekeeping | | | | |
| *18S rRNA* | GCAAGACGAACTAAAGCGAAAG | TCGGAACTACGACGGTATCT | 100 | 7262899 |
